# Memory-guided soft clustering for efficient single-cell integration with HarmonyEMA

**DOI:** 10.64898/2026.11.29.769963

**Authors:** Fengkai Liu, Xiyuan Cui

**Affiliations:** Fudan University, Shanghai, China

## Abstract

Integrating increasingly large single-cell atlases requires efficient optimization while retaining biologically useful structure. We introduce HarmonyEMA, an R/C++ implementation that adapts exponential moving average (EMA) mini-batch updates to Harmony’s batch-aware soft clustering. The method combines e-means initialization, weighted soft statistics, guarded memory across correction rounds and a final responsibility refresh before mixture-of-experts regression. We analyzed 102 fits spanning large-scale benchmarks, a 24-setting component analysis and a multi-tissue validation. Compared with official Harmony v2.0.5 under matched outer stopping rules and iteration caps, HarmonyEMA reduced mean integration time in all six benchmark settings, with reductions of 17.9-73.6%. For one million OneK1K cells, mean time decreased from 1,809.8 to 477.9 seconds; for one million Human Lung Cell Atlas cells, it decreased from 2,070.2 to 1,415.3 seconds. Cell-weighted neighborhood purity increased in all six settings. Global clustering agreement showed a dataset-dependent tradeoff: OneK1K adjusted Rand index changed from 0.501 to 0.472, while type silhouette and local purity were similar. In 1,136,218 Tabula Sapiens 2.0 cells, HarmonyEMA satisfied the native stopping rule for all three seeds, compared with two for official Harmony v2.0.5. These results support memory-guided soft clustering as a practical optimization strategy for atlas-scale integration within the Harmony framework.

## Introduction

Single-cell atlases now combine cells collected across individuals, tissues, technologies and studies. Joint analysis requires representations that reduce technical variation without removing differences among cell types and states. Integration is therefore both a statistical and a computational problem: a useful embedding must preserve the biological comparisons of interest, and its cost must permit repeated analysis as an atlas or research question changes. Harmony introduced an efficient formulation that alternates batch-aware soft clustering with cell-specific linear correction [1]. The subsequent Harmony2 study addresses scalability and regularization for large, complex datasets [2]. These developments make the contemporary Harmony implementation a relevant baseline for additional optimization research.

Harmony’s soft responsibilities connect local cell structure to its correction model. A cell can contribute to several clusters, and the resulting correction is a responsibility-weighted combination of cluster-specific effects. This interface also creates an opportunity to modify the optimization of cluster centers while retaining the correction model. Recent e-means work shows that mini-batch updates of exponentially averaged cluster statistics can reach competitive k-means distortion in substantially fewer data passes on embedding benchmarks [3]. Moving-average optimization has also been extended to fuzzy c-means [4]. Applying these ideas to Harmony requires additional design choices because its assignments depend on batch composition and its coordinates change after every correction round.

We developed HarmonyEMA to reuse soft-clustering statistics across Harmony correction rounds. The method combines e-means initialization with exponential moving average (EMA) updates of weighted soft-cluster statistics. Approximate coordinate transport and drift-dependent attenuation adapt the retained statistics to changes in the corrected embedding, while a bound on forgetting limits abrupt loss of history. A final responsibility refresh connects the finalized centers to Harmony’s existing mixture-of-experts correction. We evaluated harmonyEMA v0.3.0.9002 against the independently installed official Harmony v2.0.5 package using frozen inputs and paired random seeds. Integration times, work counts, available memory measurements, biological and batch metrics, and a component screen characterize the computational benefits and dataset-dependent tradeoffs of this adaptation.

## Results

### Memory-guided optimization within the Harmony integration loop

HarmonyEMA takes principal component analysis (PCA) coordinates and categorical batch annotations as input and returns corrected coordinates with the same dimensions. It introduces moving-average optimization at two points: initialization and the subsequent batch-aware soft clustering stage (Fig. 1). Initialization follows the mini-batch sum-and-count construction of e-means. During soft clustering, fractional responsibilities replace hard membership counts in the sufficient statistics. Cluster directions are obtained from the ratio of exponentially averaged weighted sums and masses, followed by normalization.

**Figure 1.**
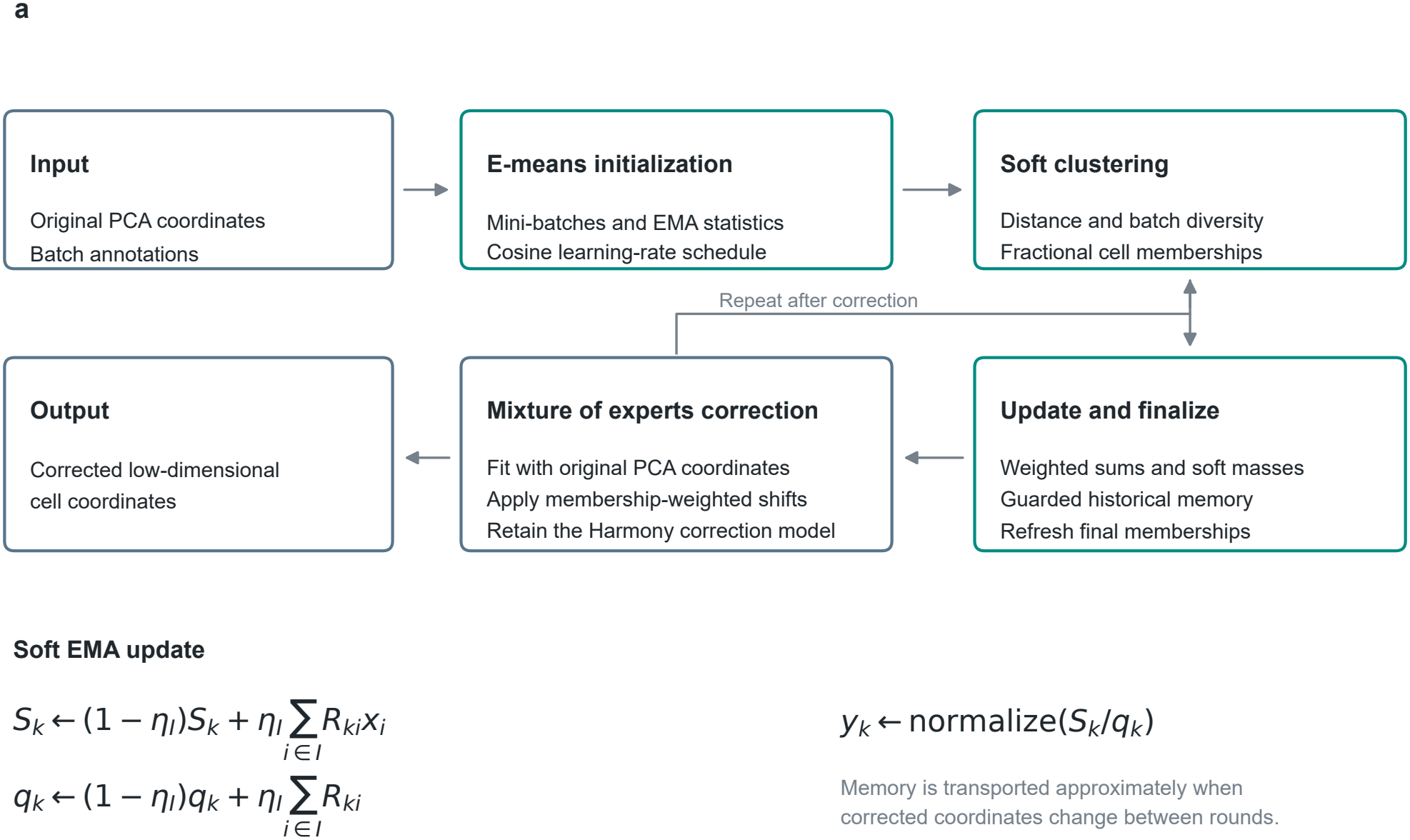
HarmonyEMA links memory-guided soft clustering to the Harmony correction model. The schematic identifies the original PCA input, e-means initialization, diversity-adjusted soft clustering, endpoint finalization, retained mixture-of-experts correction and outer iteration. The displayed equations summarize soft weighted sum and mass updates on the current normalized coordinates. Historical statistics are approximately transported and attenuated between correction rounds; the exact schedule, safeguards and final responsibility sweep are defined in Methods. This is a conceptual diagram, not simulated or observed embedding data.

The outer correction changes the space in which these statistics were accumulated. HarmonyEMA therefore translates each historical sum by a cluster-level estimate of the coordinate shift and attenuates its mass according to that shift. The translation is approximate because cells within a cluster can move differently. A continuous cosine schedule and a quarter-pass memory safeguard prevent an outer-round restart from erasing the retained state. Recovery is restricted to persistently unsupported clusters. Finally, each clustering endpoint recomputes full-data soft means and performs a separate responsibility sweep so that the finalized centers affect the regression input. That sweep is included in both runtime and assignment-work records.

We distinguish three executable modes: the full method, e-means initialization followed by the retained Harmony backend, and the retained backend alone. The latter supports internal implementation controls; the official release remains the primary external comparator. Both official Harmony v2.0.5 and HarmonyEMA use the same signed relative outer-objective stopping formula and the same maximum outer and inner budgets. Their inner stopping logic differs, and one inner epoch is not computationally equivalent between implementations. These distinctions are retained in the work accounting rather than inferred from iteration labels alone.

### Million-cell benchmarks show substantial reductions in integration time

The analysis included 102 fits: 24 large-scale fits, 72 component-screen fits on the Human Lung Cell Atlas (HLCA) core and six Tabula Sapiens 2.0 fits. The 36 main endpoint records form a subset spanning six settings from OneK1K, HLCA and Tabula Sapiens 2.0 [7-9]. HLCA core and full are related atlas inputs and do not represent independent biological cohorts. Each endpoint comparison used seeds 1, 2 and 3, with the same frozen input and evaluation panel for both methods.

On one million OneK1K cells, HarmonyEMA required a mean of 477.9 seconds, compared with 1,809.8 seconds for official Harmony v2.0.5, a 73.6% reduction (Harmony-to-HarmonyEMA mean-time ratio, 3.79) (Fig. 2a; Table 1). All three paired seeds were faster. On one million HLCA-full cells, the corresponding means were 1,415.3 and 2,070.2 seconds, a 31.6% reduction (mean-time ratio, 1.46) (Fig. 2d). At 250,000 HLCA-full cells, mean time decreased by 35.1%. HLCA-core at the same cell count showed a 21.1% reduction in its separate direct-call experiment. These are comparisons at native stopping endpoints, not times to a common biological-quality threshold.

**Table 1.** Integration time and selected quality contrasts.

| **Setting** | **Harmony v2.0.5 time (s)** | **HarmonyEMA v0.3.0.9002 time (s)** | **Time reduction (%)** | **ARI difference** | **Cell-weighted purity differ-ence** |
|---|---|---|---|---|---|
| OneK1K 1m | 1,809.8 | 477.9 | +73.6 | -0.02886 | +0.0013 |
| HLCA full 250k | 749.8 | 486.3 | +35.1 | -0.02304 | +0.0035 |
| HLCA full 500k | 1,047.2 | 859.4 | +17.9 | -0.01723 | +0.0048 |
| HLCA full 1m | 2,070.2 | 1,415.3 | +31.6 | -0.00870 | +0.0053 |
| HLCA core 250k | 724.4 | 571.3 | +21.1 | -0.00201 | +0.0053 |
| Tabula Sapiens 2.0 | 3,003.7 | 1,862.7 | +38.0 | -0.00004 | +0.0062 |

Means over three paired seeds. Positive time reduction indicates lower HarmonyEMA time. Quality differences are HarmonyEMA minus official Harmony v2.0.5 on shared panels. Purity is cell-weighted neighborhood purity. The six analyzed Tabula Sapiens runs are reported in Supplementary Table 3. Timing protocols differ by experiment and are not pooled.

**Figure 2.**
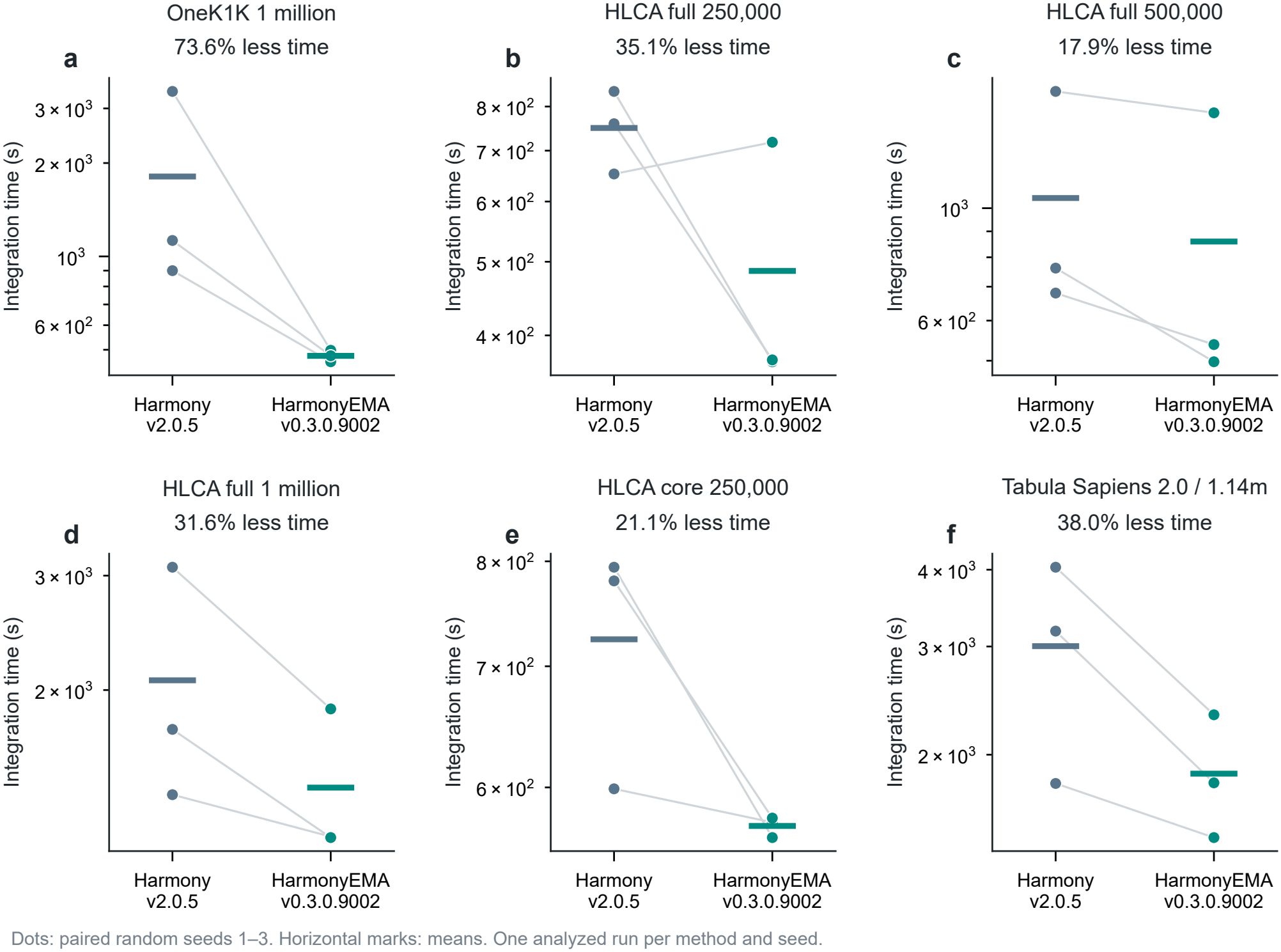
Paired integration times across six benchmark settings. Each point is one fit with seed 1, 2 or 3, and connecting lines link matched seeds. Horizontal marks show arithmetic means. Each panel uses its own logarithmic time axis. Time reductions are calculated as 100 times one minus the ratio of the HarmonyEMA mean time to the Harmony mean time. Panels a-d use the large-scale timing protocol with recorded observation overhead subtracted; e and f use direct-call timings. Panel f shows the six analyzed Tabula Sapiens 2.0 runs detailed in Supplementary Table 3. Preprocessing and evaluation are excluded.

At 500,000 HLCA-full cells, mean integration time was 859.4 seconds for HarmonyEMA and 1,047.2 seconds for official Harmony v2.0.5, a 17.9% reduction (Fig. 2c). All three paired seeds were faster. The reduction in mean time varied across settings, and measured time did not increase monotonically with cell count across execution batches. These endpoint comparisons therefore describe performance under the tested conditions; they do not establish a universal speed advantage or an empirical scaling law.

### Local biological structure is retained with setting-dependent global clustering tradeoffs

We evaluated integration on shared panels of 8,000 labeled cells, using fixed-resolution clustering agreement, cell-type average silhouette width (ASW), within-type batch ASW, graph connectivity, and cell-weighted and macro-averaged neighborhood purity. This separates biological preservation from batch mixing, following the motivation of atlas-level benchmarking [5]. All reported values are panel measurements; the full datasets participated in integration, but panel scores are not presented as full-atlas quality estimates.

Cell-weighted neighborhood purity increased in each of the six endpoint settings (Fig. 3). The mean absolute increases ranged from 0.00134 in OneK1K to 0.00618 in Tabula Sapiens. Macro-averaged purity also increased in all six, including an increase of 0.00593 at one million HLCA-full cells. These observations support preservation of measured local label structure across the tested inputs, including when population sizes are unequal. They do not by themselves establish preservation of unannotated states, trajectories or every rare cell population.

**Figure 3.**
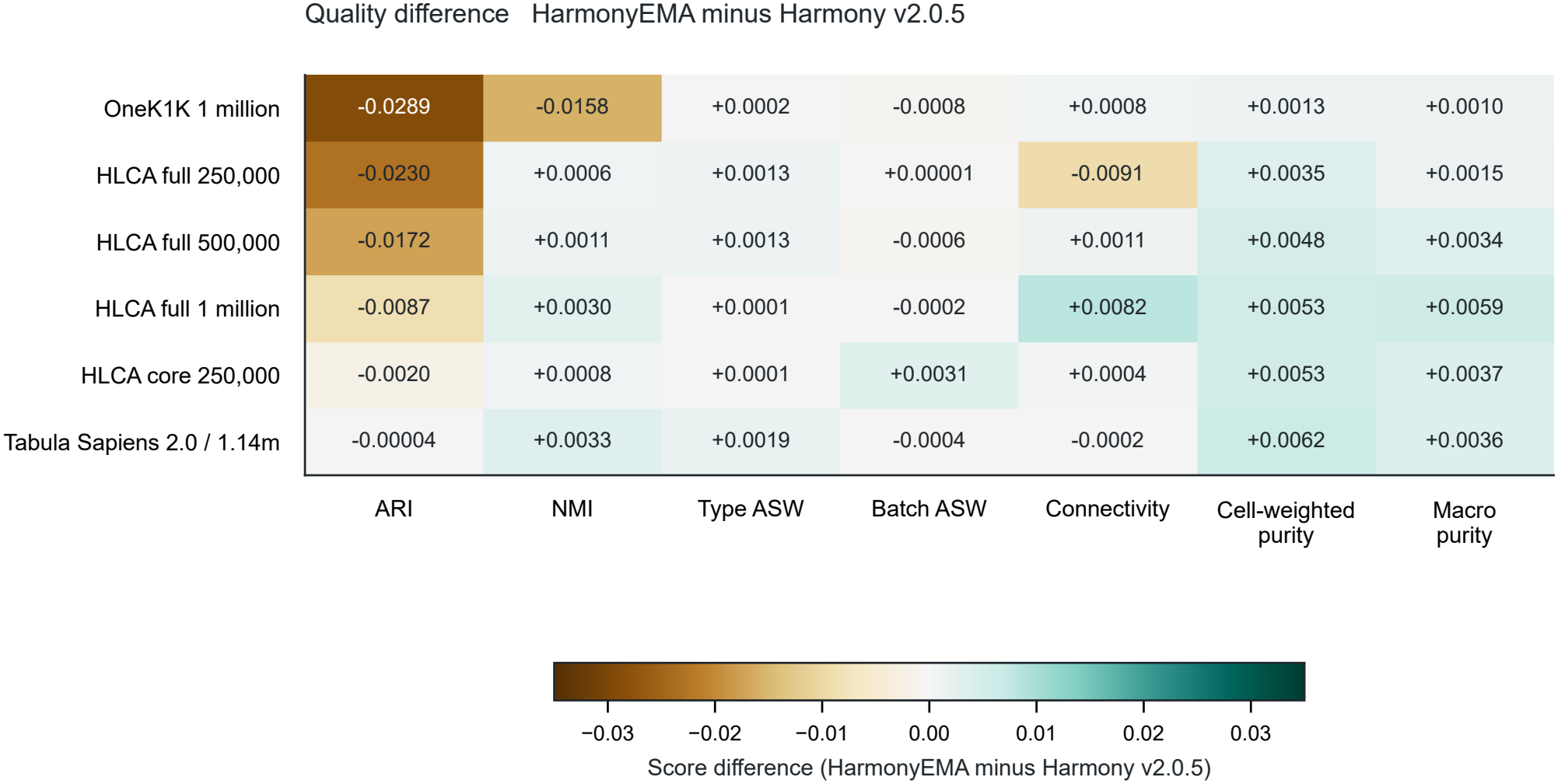
Quality changes separate local structure from global clustering agreement. Each heatmap entry shows the mean HarmonyEMA score minus the mean official Harmony v2.0.5 score across three seeds. Metrics were evaluated on a common 8,000-cell panel for each dataset. ARI and NMI use Leiden resolution 1; type silhouette is scaled to [0, 1]. Batch silhouette is evaluated within cell types and averaged over evaluable types. Connectivity, cell-weighted purity and macro purity are defined in Methods. All displayed measures favor higher values. Colors encode signed differences in the original metric units on one common scale; values are not standardized or combined into a composite score.

Global clustering metrics provided a complementary picture. In OneK1K, mean adjusted Rand index (ARI) changed from 0.5008 to 0.4720 and normalized mutual information (NMI) from 0.6707 to 0.6549. Type silhouette was similar (0.5456 versus 0.5458) and cell-weighted purity increased from 0.7278 to 0.7291. Thus the largest speed gain coexisted with a change in fixed-resolution clustering agreement. At one million HLCA-full cells, ARI changed from 0.6429 to 0.6342, NMI increased from 0.7764 to 0.7794, and graph connectivity increased from 0.8940 to 0.9022. Within-type batch silhouette differed by less than 0.0032 in absolute value across all six settings. We report these measures separately and do not construct a composite score that could obscure their different behavior.

### Fewer outer rounds reduce repeated correction work

HarmonyEMA completed OneK1K integration in four outer rounds for every seed, compared with 8-10 rounds for official Harmony v2.0.5 (mean 9.33; Fig. 4a). Mean ordinary inner epochs decreased from 37.33 to 14.67. Including one finalization sweep per EMA outer round gave 18.67 recorded assignment passes, compared with 37.33 official responsibility-update passes. These counts explain a reduction in repeated work but do not equate the cost of the underlying operations.

**Figure 4.**
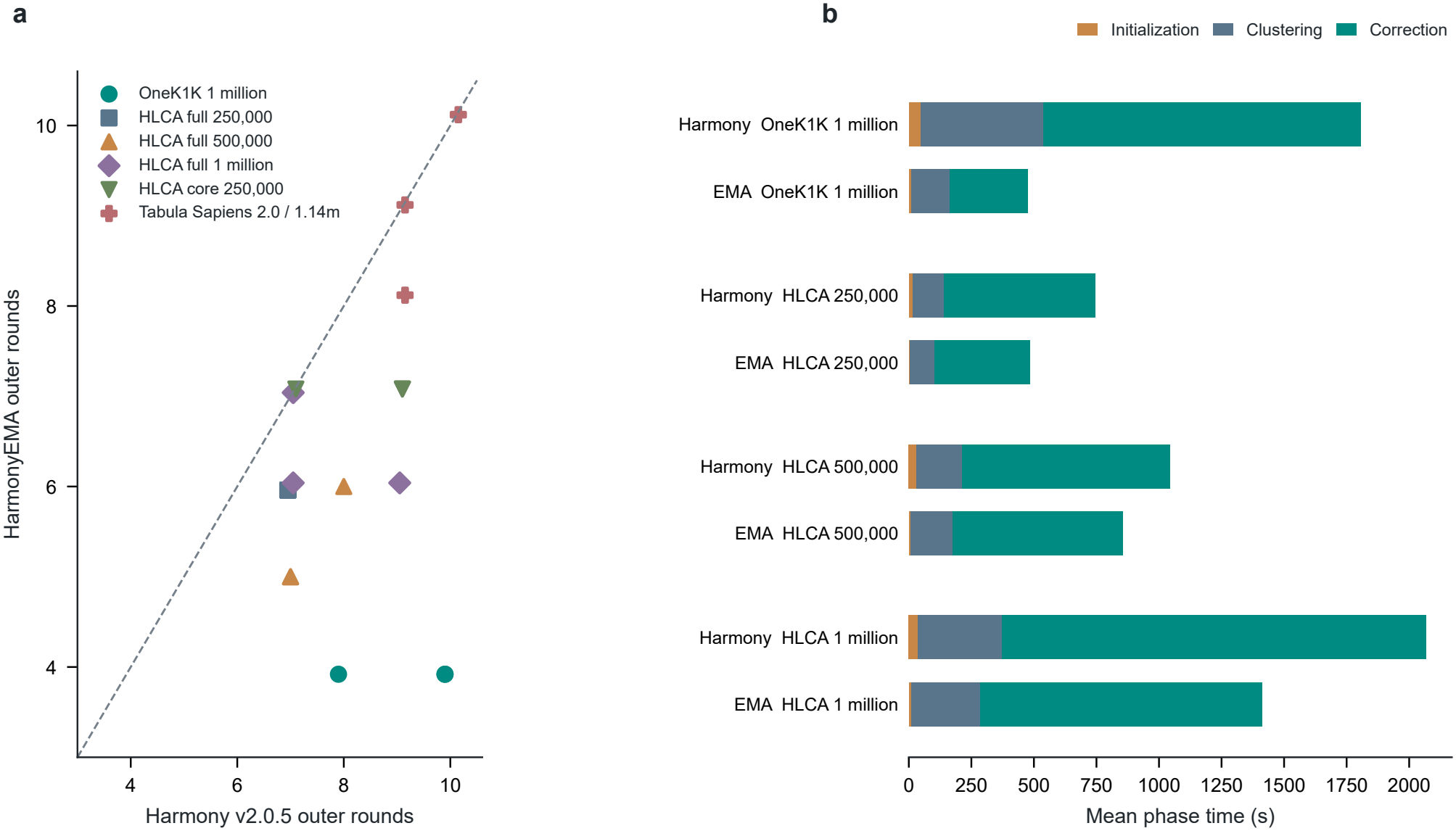
Outer-round reductions accompany changes in repeated correction cost. a, Actual outer rounds for paired fits across the six settings. Small display offsets separate overlapping points; the recorded counts are integers. The diagonal indicates equal counts. b, Mean initialization, clustering and correction times for the four settings using the large-scale observation protocol. The three phases are measured components and do not necessarily sum exactly to the total integration time because of remaining wrapper work. Correction uses the inherited model. An inner epoch or recorded assignment pass is not an equal amount of arithmetic across methods; EMA finalization is included in total time.

Phase measurements in the large-scale experiment showed that correction dominated the measured time (Fig. 4b). In OneK1K, mean correction time changed from 1,270.1 to 311.3 seconds, clustering from 488.3 to 151.4 seconds, and initialization from 47.8 to 11.2 seconds. The implementation retains the mixture-of-experts regression, so the correction-time reduction should be interpreted in the context of fewer outer rounds, the responsibilities they produce and execution variation. It is not evidence of a newly accelerated regression kernel. At one million HLCA-full cells, the number of outer rounds changed from 7.67 to 6.33 and mean correction time from 1,695.7 to 1,127.1 seconds.

Process-level memory measurements likewise showed a setting-dependent result. Mean peak proportional set size in the large-scale protocol was approximately 4,615 MiB for official Harmony v2.0.5 and 4,378 MiB for HarmonyEMA in OneK1K. At one million HLCA-full cells, it was approximately 4,329 and 4,472 MiB. These values include the R process and observation snapshots; they are not isolated algorithm workspace measurements. The evidence therefore supports feasible million-cell execution with similar measured process memory, rather than a general memory-reduction claim.

### Component analysis identifies tunable operating points and implementation controls

A 24-setting, three-seed screen on 250,000 HLCA-core cells examined initialization budget, soft batch size, peak learning rate, schedule, revival and stopping thresholds (72 fits; Fig. 5 and Supplementary Fig. 1). The full default used 571.3 seconds on average, compared with 724.4 seconds for official Harmony v2.0.5 and 613.9 seconds for e-means initialization followed by the retained Harmony backend. Its ARI was 0.6195 versus 0.6215 for the official package, while within-type batch silhouette and macro purity were higher by 0.00311 and 0.00370, respectively. The screen exposed practical candidates for further evaluation. Reducing initialization to one epoch gave a mean of 253.5 seconds, ARI 0.6190 and macro purity 0.4860. A soft batch size of 2,048 gave 255.0 seconds, ARI 0.6219 and macro purity 0.4853. These are exploratory operating points selected from a measured screen, not replacements for the frozen default or independently validated improvements on every dataset. Complete results for all three seeds are provided in Supplementary Tables 8-9.

**Figure 5.**
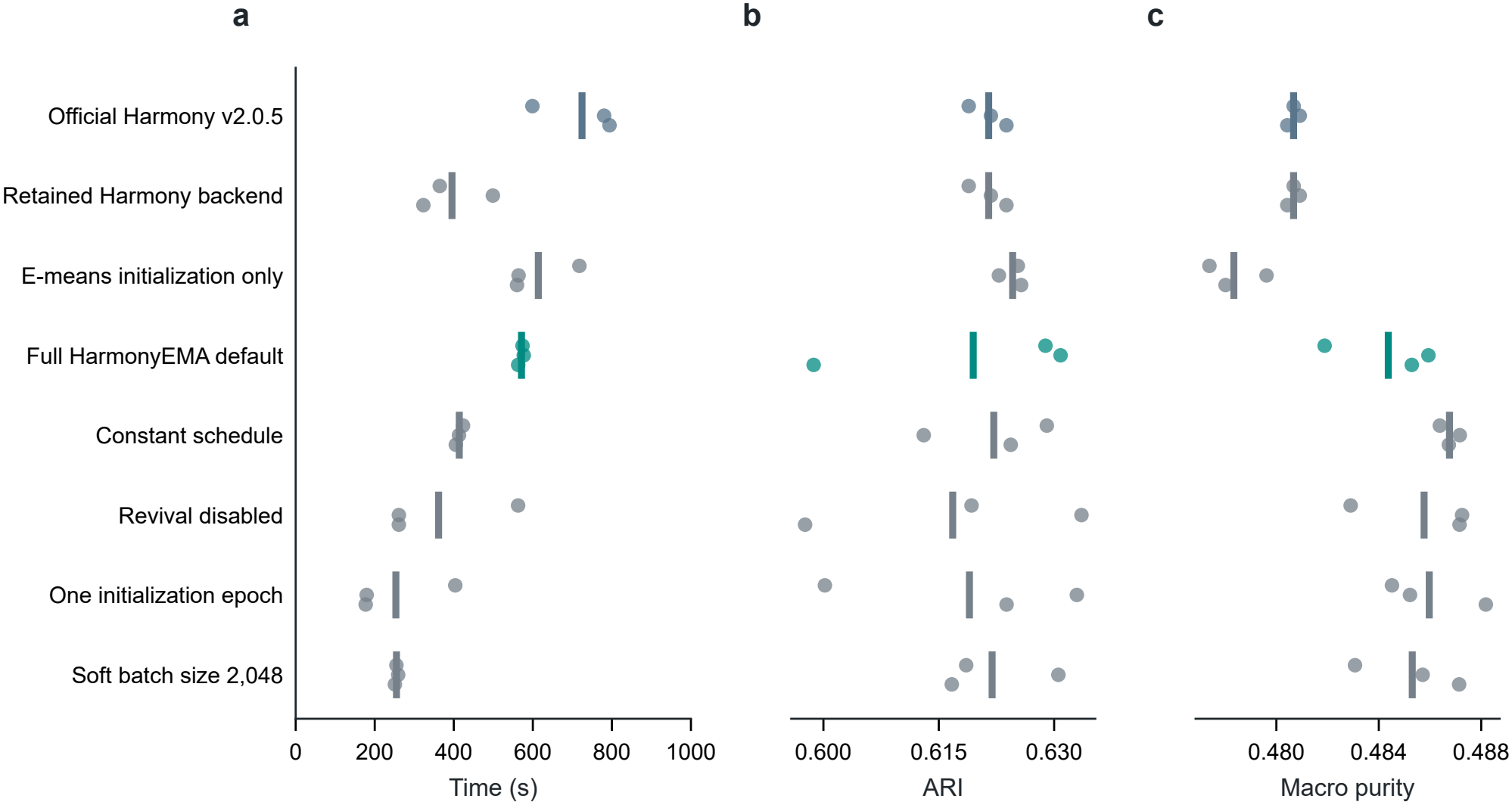
Component comparisons on 250,000 HLCA-core cells. Selected settings from the 24-setting public-interface screen are shown for time, fixed-resolution ARI and macro neighborhood purity. All three seeds are displayed; short vertical marks show means. The full default and independent official package are highlighted. The retained Harmony backend is an internal implementation control and produces the same saved full-embedding hash as the official package for each seed despite different recorded times. Initialization budget and soft batch alternatives are exploratory settings, not a retuned main default. The 24-setting summary is in Supplementary Table 2; all 72 fits, effective controls and equal-output groups are provided in Supplementary Tables 8-11.

Internal controls constrain attribution. The retained Harmony backend produced the same saved full-embedding hashes as the official package for each seed, but its mean recorded time was 395.5 seconds. Several requested EMA settings also produced identical output hashes and quality metrics despite different elapsed times. For example, the default, explicit batch size 8,192 and requested soft peaks 0.1 and 0.2 shared outputs within each seed. Protective parameter bounds and default values can make requested settings effectively equivalent. Timing differences among such records do not establish a benefit of a distinct algorithmic treatment. The screen also lacks isolated removal of coordinate transport or the final responsibility refresh; their implemented roles are described mechanistically rather than assigned separate causal speed gains.

### Multi-tissue validation supports efficient integration with retained local structure

Tabula Sapiens 2.0 supplied a distinct multi-tissue setting with 1,136,218 cells, 24 donors and 28 tissues [9]. Its 180 recorded annotation categories included an unknown category; the evaluation panel represented 179 annotated cell types. The donor was the correction covariate. Tissue identity was retained for interpretation and for within-tissue, within-type batch evaluation. Uniform Manifold Approximation and Projection (UMAP) projections of the same 8,000-cell panel illustrate the tissue and donor composition of the resulting embeddings (Fig. 6); quantitative claims rely on the metrics rather than visual mixing.

**Figure 6.**
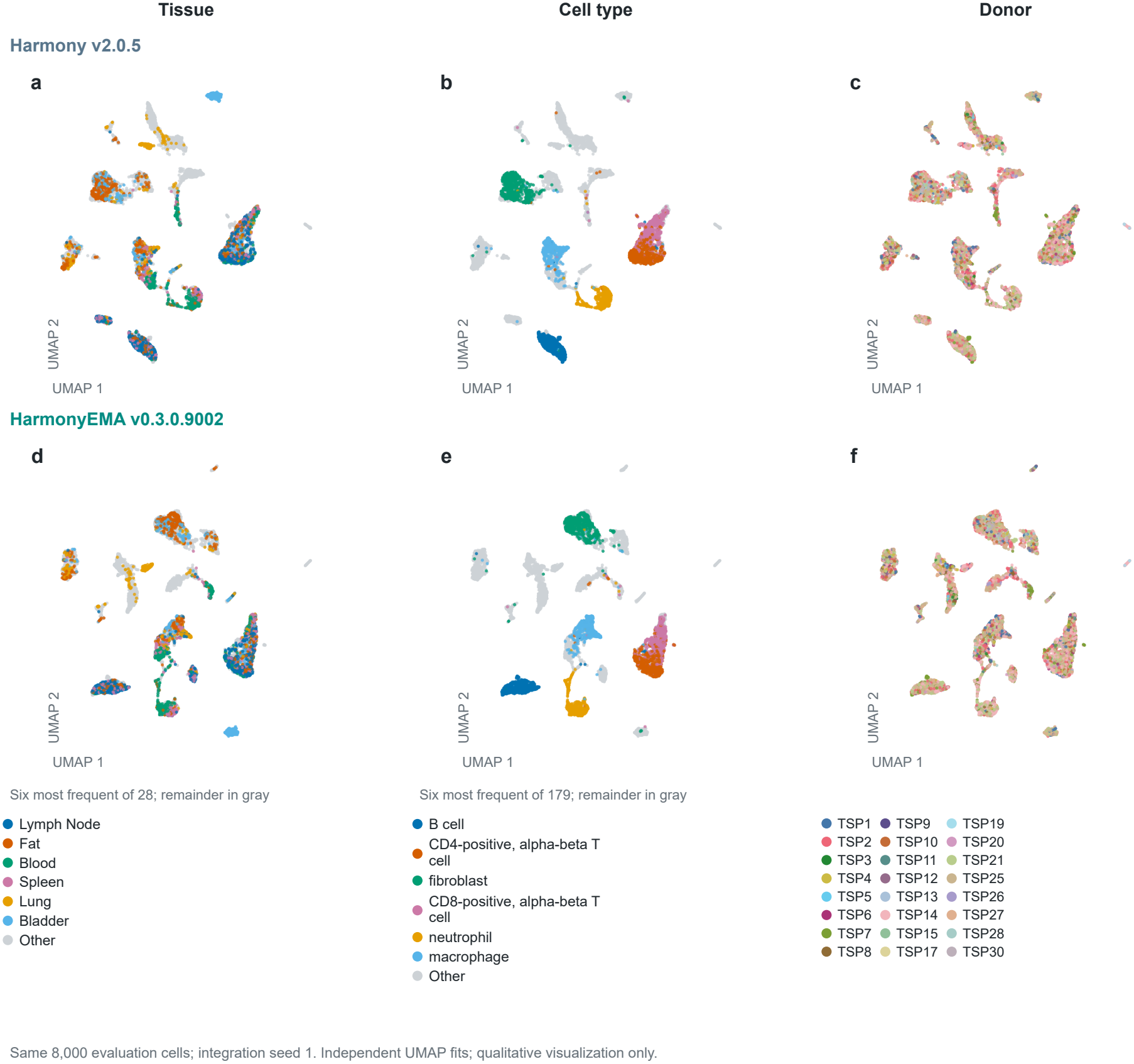
Multi-tissue visualization of the Tabula Sapiens evaluation panel. a-c, official Harmony v2.0.5; d-f, HarmonyEMA v0.3.0.9002. The same 8,000 cells from seed 1 are visualized for both methods. Columns show tissue, cell-type annotation and donor. UMAP was fitted separately to each corrected embedding with identical settings; positions, orientations and distances across the two projections are not directly comparable. Tissue and cell-type colors highlight the six most frequent panel categories, with remaining categories grouped as Other for display only. All 24 donors retain distinct categories. Complete annotation categories, display mappings and panel counts are reported in Supplementary Table 17; cell-level projected coordinates are retained for the planned reproducibility release. The projections provide qualitative context and are not used to calculate integration scores.

HarmonyEMA satisfied the native outer stopping rule for all three seeds, whereas official Harmony v2.0.5 satisfied it for two. The official seed-2 fit reached the ten-round cap without satisfying the threshold. This is a difference in attainment of the specified numerical rule within the tested budget; it is not a proof of mathematical convergence or a statement that the official endpoint is biologically unusable. Mean ARI was 0.5476 for HarmonyEMA and 0.5477 for official Harmony v2.0.5. NMI was 0.7238 versus 0.7205, cell-weighted purity 0.6004 versus 0.5943, and within-tissue, within-type batch silhouette 0.80446 versus 0.80400.

Mean integration time in the analyzed Tabula Sapiens 2.0 runs was 1,862.7 seconds for HarmonyEMA and 3,003.7 seconds for official Harmony v2.0.5, a 38.0% reduction (Fig. 2f; Table 1). Supplementary Table 3 reports the six run-level timings, outer rounds and assignment-pass counts. Together with the quality metrics, these results extend the evaluation to a multi-tissue atlas while keeping numerical stopping and biological preservation as separate outcomes.

### Supporting experiments and software validation

Earlier experimental reports extend the evaluated application range to 500,000 OneK1K cells, two million HLCA-full cells and the 90,261-cell RNA component of GSE194122 [10]. Their reported mean time reductions were 47.8%, 29.6% and 26.7%, respectively. These rounded report summaries are preserved in Supplementary Table 4 with their provenance, separately from the current endpoint records that can be recompiled fit by fit. Historical fixed-budget experiments are likewise retained with their own package versions and preprocessing. This preserves the broader research record without combining different protocols into a single performance estimate.

The experimental R package exposes matrix, Seurat and SingleCellExperiment interfaces. Its archived release validation recorded zero errors and zero warnings in R CMD check, with one note concerning unavailable optional packages. The matrix example was executed; the Seurat example was syntax checked in that validation environment. A source-identity audit confirmed that all 50 regular files in the experimental release archive matched the retained package tree. Exact source and input identities are therefore carried alongside the numerical results rather than inferred from version strings alone.

## Discussion

HarmonyEMA reduced mean integration time across all six endpoint settings. The largest reduction occurred in OneK1K, where fewer outer rounds accompanied lower clustering and correction times. The million-cell lung benchmark and the multi-tissue Tabula Sapiens experiment extended the timing benefit to different atlas compositions. Cell-weighted neighborhood purity increased across the six evaluation panels, whereas fixed-resolution clustering agreement varied with the dataset. These results support memory-guided soft clustering as a practical optimization strategy within Harmony, with biological effects that depend on the dataset and evaluation metric.

The methodological contribution concerns the treatment of moving-average statistics in an embedding that changes after each correction round. The underlying EMA updates, initialization strategy and empirical parameter laws originate in e-means [3], and moving-average fuzzy clustering is also being developed independently [4]. HarmonyEMA adapts these ideas through approximate transport of historical statistics, drift-dependent attenuation, protection against abrupt forgetting and a final responsibility refresh before the retained regression step. The component screen evaluates practical configurations; dedicated ablations are still needed to quantify the individual effects of transport, memory protection and finalization. Reference-atlas mapping methods such as Symphony address a different computational task, so runtime comparisons require a matched problem definition [6].

Numerical stopping, biological stability and computational cost should remain distinct outcomes. The official signed outer rule can be satisfied by a sufficiently small improvement or by an objective increase. Different inner update paths can also reach different stopping endpoints. Accordingly, this study reports native rule attainment, actual work, elapsed time and biological metrics separately. The observed equivalence of some saved outputs under substantially different elapsed times further motivates repeated, interleaved timing experiments with effective-parameter and hardware records. Such controls are particularly useful when optimization changes alter both arithmetic work and the number of outer corrections.

The evaluation used CPU execution, three algorithmic seeds per condition, and label-informed reference and evaluation sampling. Shared panels support paired comparisons but do not estimate full-atlas quality or establish statistical noninferiority. The present experiments also leave GPU performance, mathematical convergence and preservation of every rare cell state unresolved. Full-atlas assessment, held-out datasets and repeated interleaved timings with complete hardware and effective-parameter records would test how broadly the observed benefits extend. The package and input identities and the seed-level numerical records in Supplementary Tables 5-18 make the reported results traceable. The retained source archive and planned reproducibility release provide a basis for further evaluation.

## Methods

### Algorithm overview and notation

We developed HarmonyEMA by adapting e-means optimization to the soft-clustering stage of Harmony while retaining its mixture-of-experts batch correction framework [1-3]. The algorithm accepts a supplied low-dimensional embedding and categorical batch covariates. Each outer round alternates between batch-aware soft clustering of the current corrected embedding and weighted ridge correction of the original embedding. Our full implementation combines e-means initialization, mini-batch updates of spherical cluster directions, persistent exponential moving averages, approximate transport after coordinate changes, guarded cluster recovery, and an explicit responsibility refresh before correction. We also provide initialization-only and retained-Harmony backends for component comparisons.

In the initialization-only mode, the e-means centers feed the retained Harmony clustering and correction path. The full mode changes both initialization and subsequent center optimization. These modes permit comparisons within the same package, while the separately installed official package remains the external software baseline. We do not interpret a backend comparison as an isolated intervention on every individual mechanism.

Let *Z*^0^ contain the original *d*-dimensional coordinates of *N* cells, with cells as columns. At the beginning of a clustering round, column normalization of the current corrected coordinates gives *X*. The *K* columns of *Y* are unit-norm cluster directions. Responsibilities *R* have *K* rows and *N* columns, are nonnegative, and sum to one for each cell. The binary matrix Φ encodes *B* batch levels; with multiple covariates, each cell has one nonzero entry per covariate. We define the global level frequencies, soft cluster masses, observed batch counts, and expected counts as follows:

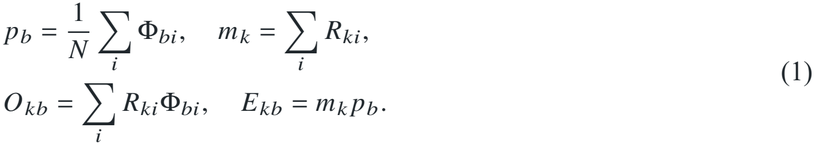

The squared distance between normalized coordinates and cluster directions is *D*, and we monitor the inherited smoothed clustering objective with distance, entropy, and batch-diversity terms [2]:

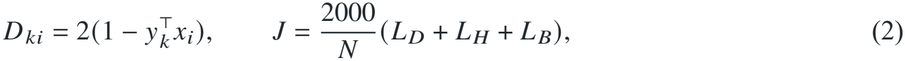

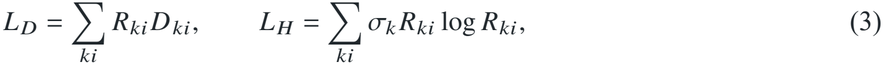

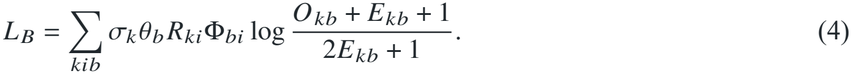

We use the convention 0 log 0 = 0; numerically, the entropy term uses a truncated logarithm. Here *σ*_*k*_ controls assignment softness for cluster k, and *θ*_*b*_ controls the diversity penalty for batch level b. The normalization factor 2000/*N* and the pseudocounts are retained from the implementation. Stochastic mini-batch updates are not required to decrease this objective at every step.

### E-means initialization

We initialize centers by sampling *K* normalized input cells, then apply mini-batch e-means [3]. Cell order is reshuffled for each initialization epoch. Hard nearest-center assignments provide mini-batch sums *s* and counts *n*. Running sums *S* and counts *q* are updated by exponential averaging, with initially small positive counts:

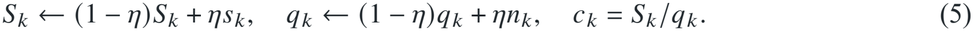

Initialization centers are not renormalized after each mini-batch. During the final initialization epoch, we additionally accumulate ordinary cluster sums and counts and replace supported centers by the resulting last-epoch means. These statistics use assignments made while centers evolve; no additional Lloyd assignment pass is performed. The output centers are then normalized and used to initialize soft responsibilities by column-wise softmax of −*D*/*σ*, before introducing batch-diversity factors.

The default initializer uses five epochs. Unless overridden, batch size and peak update rate follow the empirical e-means rules, with *T* denoting the initialization budget:

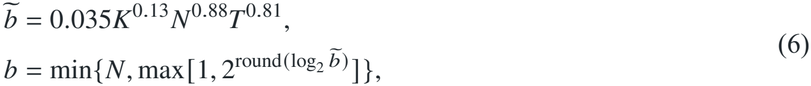

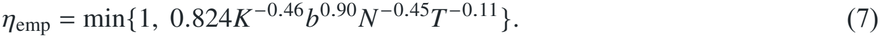

The implementation divides the unrounded batch estimate by eight when *N* exceeds two million. An explicit batch override bypasses this rule. Initialization anneals its update rate by a cosine schedule from the empirical peak to 0.1 times that peak. Every five mini-batch updates, centers with EMA counts below 0.1 times the mean may be revived by splitting a donor sampled proportionally to its count. The donor and revived cluster receive half the donor count and opposite alternating-coordinate multiplicative perturbations of magnitude 1/128. A donor is used at most once per recovery check.

### Batch-aware soft EMA updates

At the first soft-clustering round, we initialize *q*_*k*_ = 10^−10^ and *S*_*k*_ = *q*_*k*_ *y*_*k*_, independently of the initialization-stage statistics. Subsequent outer rounds retain and transport these soft-stage statistics. For a mini-batch *I*, we first remove its previous responsibility contributions from *O* and *E* and clamp negative numerical residuals to zero. Using these leave-mini-batch-out statistics, we compute batch-adjusted log weights:

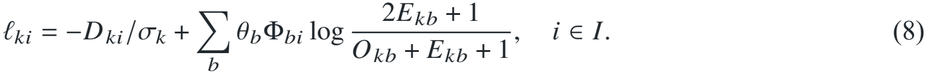

Subtracting the largest log weight in each column before exponentiation gives a numerically stable softmax. We replace the corresponding responsibilities and restore their contributions to *O* and *E*. Unlike the hard initializer, the subsequent updates use soft mini-batch sums and masses:

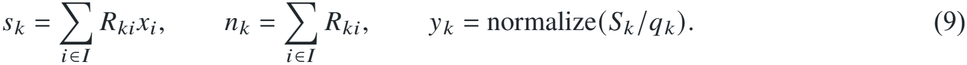

Here *n*_*k*_ is the current mini-batch soft mass, *q*_*k*_ is its exponentially averaged history, and *m*_*k*_ is the full-data soft cluster mass. We apply equation 5 to these statistics and normalize each supported center direction after every mini-batch. Each soft epoch processes a new random permutation of all cells. We recompute *O* and *E* from the full responsibility matrix at epoch endpoints to limit accumulated numerical error. The soft-stage batch size is independently configurable; Harmony’s block-fraction option applies only to the retained Harmony backend.

### Continuous annealing and bounded forgetting

For soft clustering, we evaluate equations 6 and 7 with *T* = *H* = 4, independently of the permitted inner-epoch cap. We additionally bound the peak rate to avoid immediately erasing retained history:

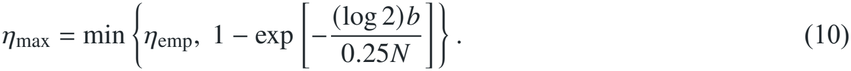

Under mini-batch EMA decay alone, this safeguard gives retained history a nominal half-life of at least one quarter of a data pass at the peak update rate; cross-round attenuation is applied separately. It is specific to our Harmony adaptation and is separate from the empirical e-means law. Let *a* denote cumulative soft-update passes across outer rounds. For floor ratio *f*, the continuous schedule and the rate for a mini-batch of size |*I* | are:

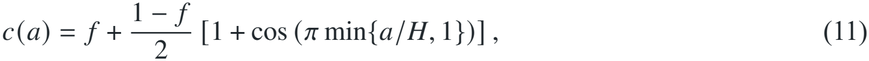

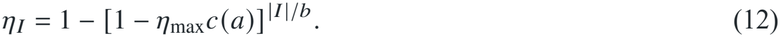

We use *f* = 0.1 by default. The schedule does not restart between outer rounds and reaches its floor after four cumulative soft passes. The exponent adjusts the final partial mini-batch. A constant-schedule option sets *c*(*a*) to one. Finalization sweeps do not advance this schedule. The initializer retains its separate cosine schedule and is not subject to the quarter-pass bound.

### Approximate transport of persistent statistics

Because batch correction changes the coordinates, directly reusing historical sums would mix statistics from different representations. At the next outer round, we compute the mean of the new normalized coordinates using the stored responsibilities and compare it with the reference mean saved at the preceding clustering endpoint:

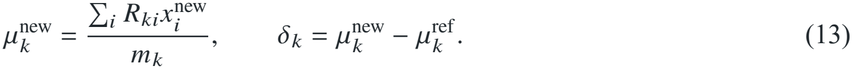

We translate the historical sum by the estimated shift and attenuate both the sum and its mass:

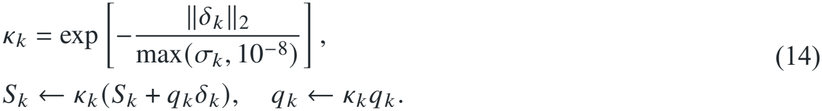

Clusters with negligible current mass are skipped. This is an approximate transport, since historical assignments differ and coordinate correction followed by normalization is not a uniform translation. The saved reference uses the final refreshed responsibilities, whereas the persistent sums and masses remain the running EMA state. The first assignment update of the new outer round uses the regression-updated centers; transported statistics subsequently influence the center updates.

### Guarded recovery and inner stopping

We use a stricter recovery criterion for soft clustering than for initialization. A cluster is considered unsupported in an epoch only if its total soft mass is below one and it wins no cell’s maximum-responsibility assignment. Recovery requires at least two consecutive unsupported epochs and an EMA count below 0.1 times the mean. Supported donors are split using the perturbation rule described above, followed by normalization. Recovery is omitted in the last permitted inner epoch. A positive recovery-interval setting enables this guarded epoch-level check; setting it to zero disables both initialization and soft recovery.

After each soft epoch, we evaluate the objective and a mass-weighted discrepancy between EMA directions and full-data soft means:

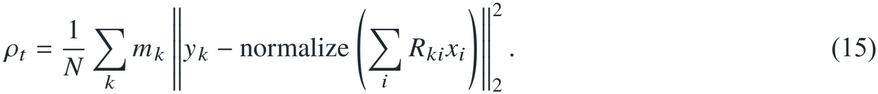

Starting with the second epoch, the inner loop may stop when no recovery occurred and both the relative objective change and this residual fall below the inner tolerance:

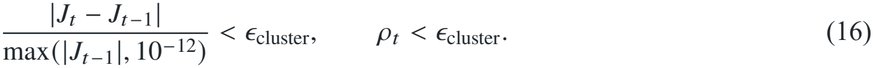

### Finalization and retained ridge correction

At an inner stop or epoch cap, we replace supported centers by normalized full-data soft sums. We then perform one additional deterministic sweep in original cell order to refresh responsibilities using the finalized centers and sequentially updated batch statistics. This sweep does not update EMA statistics. We recompute batch statistics and the objective, replacing the last stored inner objective with its post-finalization value. This explicit refresh ensures that finalized centers affect the responsibilities consumed by correction. One finalization sweep is recorded per outer round and is included in integration time.

The finalized centers are not recomputed again from the refreshed responsibilities before regression. We save the refreshed full-data means as references for the next transport step while preserving the running EMA statistics separately. Assignment-pass counts include ordinary soft epochs and finalization sweeps, but exclude other full-data calculations such as residual evaluation, center-mean computation and objective evaluation. We therefore use these counts to describe the optimization path, rather than as a complete estimate of computational operations. We retain the weighted ridge mixture-of-experts correction implemented in official Harmony v2.0.5 [1,2]. In the unfiltered case, Φ^*^ is the (*B* + 1) × *N* design matrix including an intercept, *R* _*k*_ is the *k*th row of *R*, and Λ_*k*_ is a (*B* + 1) × (*B* + 1) diagonal penalty matrix with a zero intercept penalty. The cluster-specific coefficient matrix is:

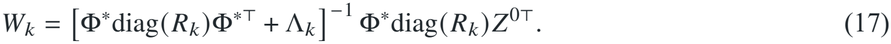

Insufficiently represented batch levels are excluded using the inherited representation cutoff. When levels are filtered, the same calculation uses the corresponding restricted design, responsibility vector and original-coordinate matrix. The intercept updates the cluster center and is then zeroed before subtracting the responsibility-weighted batch effects. Each correction starts from the original embedding *Z*^0^. Automatic regularization sets the penalty for batch level b in cluster k to *λ*_*kb*_ = *αE*_*kb*_, with *α* = 0.2; the intercept remains unpenalized. Sparse design handling and the single-covariate arrowhead calculation are inherited from the Harmony implementation.

### Outer stopping and software implementation

All harmonyEMA backends use the signed relative outer-objective improvement rule used by official Harmony v2.0.5:

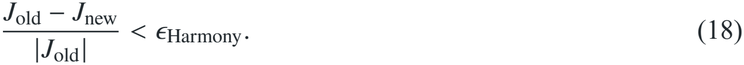

The checked values are clustering-endpoint objectives; the rule is evaluated after correction. Because it is signed, an objective increase can also trigger stopping. Corrected-embedding displacement is retained only as a diagnostic. We therefore distinguish satisfaction of this numerical rule from mathematical convergence or stabilization of biological quality. Disabling outer early stopping preserves the requested outer budget.

The experimental defaults were at most ten outer rounds and four inner epochs, with outer and inner tolerances of 0.01 and 0.001. The official comparator and full EMA share the outer rule but differ in their inner criteria and update costs. Official Harmony v2.0.5 holds centers fixed within the inner loop, whereas full EMA updates centers within mini-batches. The official package’s moving-window inner stop is not reached with a four-epoch cap; full EMA can stop after two epochs. We record actual outer rounds, inner epochs and additional finalization passes rather than treating epochs as equal units of computation.

We implemented the method in R and C++ with RcppArmadillo, using float-valued internal matrices by default. The frozen experimental release was harmonyEMA v0.3.0.9002. The retained Harmony backend is distinct from the independently installed official Harmony v2.0.5 comparator. The method returns corrected low-dimensional coordinates and does not modify gene-expression measurements.

Unless otherwise specified, we use *σ* = 0.1, *θ* = 2, a batch-representation cutoff of 10^−5^ and no small-batch discount through *τ*. Explicit peak or batch-size overrides are interpreted before the soft-stage forgetting safeguard, so different requested values can produce the same effective update rate.

### Datasets and integration covariates

The benchmarks comprised OneK1K at 1,000,000 cells, HLCA full at 250,000, 500,000 and 1,000,000 cells, HLCA core at 250,000 cells, and all 1,136,218 cells in the selected Tabula Sapiens 2.0 file. OneK1K used the count matrix *X*, pool_number as the integration covariate and cell_type as the reference annotation; the fitted subset contained 75 pools. HLCA used raw/X, dataset as the integration covariate and ann_finest_level as the reference annotation, with 48 dataset levels in the full-atlas subsets and 14 in the core subset. Tabula Sapiens used raw/X, donor_id as the integration covariate, cell_type as the reference annotation and tissue_in_publication for tissue-aware sampling and diagnostics. Its source file contained 24 donors and 28 tissues. Tissue was not supplied as a batch covariate. HLCA core overlaps HLCA full and was treated as a development dataset rather than an independent validation cohort.

### Frozen reference preprocessing and annotation-informed sampling

Preparation used a fixed reference of up to 50,000 cells per dataset and random seed 20261126. OneK1K and HLCA reference cells were stratified jointly by batch and reference cell-type label; Tabula Sapiens reference cells were stratified by batch, tissue and label. The sampling routine retained at least one observation per observed stratum when the allocation allowed, then assigned remaining observations approximately in proportion to residual stratum size. Reference labels therefore informed preprocessing sample selection as well as evaluation. They did not enter the Harmony objective, center updates or stopping rules. Both methods received the same frozen PCA matrix and cell ordering.

Counts were normalized to 10,000 counts per cell and log1p-transformed. Up to 2,000 highly variable genes were selected with Scanpy’s seurat flavor [13] and the batch key. The reference expression matrix was centered and divided by reference gene standard deviations using ddof=1; zero standard deviations were replaced by one, and standardized values were clipped to [−10, 10]. A 30-component PCA was fitted with scikit-learn’s ARPACK solver [14]. Other cells were normalized using their total counts across all input genes, transformed with the frozen gene selection and scaling parameters, and projected through the same PCA model in blocks. Existing prepared inputs were reused after hash verification. The nested sampling order placed reference cells first and the remaining cells afterward in randomized order, so the shared reference and evaluation cells occurred in each tested scale. PCA and scaling were not refitted separately for the two integration methods.

### Evaluation panel and graph construction

Each dataset used a frozen panel of up to 8,000 annotated cells, sampled from the annotated reference cells. OneK1K and HLCA panels were stratified by label; the Tabula Sapiens panel was stratified by tissue and label. Empty, missing, unknown, unassigned and similar non-annotation strings were excluded from panel eligibility, while unlabelled cells could remain in fitting. Thus the evaluation panel was not held out from PCA estimation. All selected cells participated in integration, but reported quality metrics were computed on the panel rather than the complete million-cell embedding. Panels were shared across methods, seeds and nested scales within a dataset.

On each corrected panel embedding, exact nearest-neighbor search identified 15 non-self neighbors using the default Euclidean metric. Directed edge weights were exp[−*d*_*ij*_/max(median_*i*_(*d*), 10^−8^)], where the median used the 15 neighbor distances of the source cell. The graph was symmetrized by taking the maximum of each pair of directed weights. Leiden clustering [12] used RBConfigurationVertexPartition, weighted edges, resolution_parameter=1.0, n_iterations=-1 and seed=0. The Leiden resolution was fixed rather than optimized against cell-type labels. ARI and normalized mutual information compared these clusters with reference labels; NMI used the scikit-learn default arithmetic normalization.

### Quality measures and tissue-aware diagnostics

Cell-type ASW was computed as 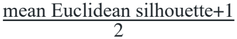. For batch mixing, silhouettes were computed using batch Euclidean silhouette labels separately within each cell type; the score for a type was the cell mean of 1 − |silhouette|, followed by an unweighted mean across evaluable types. A type was evaluable when its number of distinct batches was greater than one and smaller than its number of panel cells. Graph connectivity was the largest connected-component fraction in the type-induced graph, averaged equally across types. Micro neighbor purity averaged each cell’s fraction of same-label neighbors over all panel cells; macro purity first averaged within each type and then equally across types. These related diagnostics were reported separately, without forming a composite integration score.

Tabula Sapiens additionally underwent separate within-tissue evaluations. Tissues with fewer than 30 panel cells or fewer than two distinct labels were not evaluated. The tissue-and-label batch mixing score was the unweighted mean of evaluable type-specific batch scores across qualifying tissues. These diagnostics distinguish donor mixing within comparable populations from indiscriminate mixing across organs; they do not establish biological equivalence or rule out overcorrection.

### Execution, timing and analysis scope

Default comparisons used the independently installed official Harmony v2.0.5 package and harmonyEMA v0.3.0.9002, 30 principal components, 100 soft clusters, theta=2, sigma=0.1, automatic lambda, one computational thread and seeds 1, 2 and 3. The maximum budgets were ten outer rounds and four inner epochs, with native objective-based stopping enabled. Initialization was additional to these inner-loop budgets: official Harmony v2.0.5 used its built-in ten k-means iterations, whereas HarmonyEMA used five e-means initialization epochs by default. Each integration call included initialization, clustering, correction and any finalization pass, while excluding expression preprocessing, process startup, output export and quality evaluation. Large-scale runs used observation callbacks and subtracted recorded snapshot and diagnostic overhead; the HLCA core ablation and Tabula Sapiens used direct public-interface timings without such callbacks. These timing protocols were kept distinguishable. The archived R sessions report R 4.4.3, Ubuntu 24.04.5 and OpenBLAS 0.3.34; the preserved production-run metadata do not record the CPU model.

The current-version analysis contains 102 fits: 24 large-scale runs, 72 HLCA-core runs spanning 24 configurations and six Tabula Sapiens 2.0 runs. The default HLCA-core comparison is a subset of the 72 component-screen runs. Each method contributes one analyzed run per seed in each setting. Results are descriptive means and sample standard deviations over optimization seeds, not independent biological replicates. Time reduction is 100 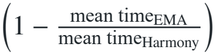 . Native stopping endpoints were not matched for biological quality. Adverse quality time_EMA_ time_Harmony_ changes and settings with equivalent output hashes are reported, and no statistical noninferiority claim is made.

### UMAP visualization

We visualized the seed-1 Tabula Sapiens 2.0 evaluation embeddings with umap-learn 0.6.0 [11]. UMAP was fitted independently to each 8,000 × 30 corrected embedding using n_neighbors=15, min_dist=0.3, n_components=2, metric=euclidean, random_state=0, transform_seed=0, n_epochs=500, spectral initialization, one thread and compatibility_layout=True. Cell identity and order were verified against the panel metadata and saved hashes. Both projections use the same category colors. Tissue and cell-type panels highlight the six most frequent categories with the remainder grouped only for display; all donor categories are retained. The complete annotation categories, display mappings and panel counts are reported in Supplementary Table 17. Cell-level projected coordinates are retained for the planned reproducibility release.

## Data availability

This study reanalyzes public OneK1K, Human Lung Cell Atlas, Tabula Sapiens 2.0 and GSE194122 datasets [7-10]. Dataset accessions, selected file versions, batch annotations and preprocessing are described in Methods and Supplementary Tables 1 and 15. The numerical data supporting the reported timing, work and quality comparisons are provided in the Supplementary Information: all 36 primary endpoint fits in Tables 5-7, all 72 component-screen fits in Tables 8-9, effective controls and equal-output groups in Tables 10-11, and endpoint summaries and contrasts in Tables 12-14. The six HLCA-core endpoint fits are also part of the 72-fit component screen; the current analysis therefore contains 102 distinct fits. Additional report-level and legacy results are identified separately in Tables 4 and 18.

Version-specific public input download links and available recorded input checksums are listed in Supplementary Table 15, with software identities in Table 16. The Figure 6 annotation categories and display counts are listed in Table 17. Original repositories provide the expression inputs. Full-cell fitted embeddings, cell-level visualization coordinates and detailed run logs are retained by the authors for the planned reproducibility release. Original data remain subject to the source collections’ terms. This study did not deposit new primary sequencing data.

## Code availability

We plan to make the source code and reproducibility materials publicly available after publication of this article at https://github.com/kkaadd007/Fengkai-Liu. The prepared materials include the frozen harmonyEMA v0.3.0.9002 source archive, benchmark scripts, plotting code and package identity records. The experimental archive has SHA-256 23bd97b2be20dfa687e2ebc7a3728cbe91e0d0aef0b155c26a9c370c7f590a67. The official Harmony v2.0.5 comparator archive is version 2.0.5, SHA-256 907a3c4808656f6bad5a8e314704f92a0cb159ae298390315d5c73794d9a0c6c. Source-code licensing and upstream attribution are retained in the prepared archives.

## Ethics statement

The work uses previously released single-cell datasets and involves no new participant recruitment or specimen collection. Original study publications and data repositories describe participant consent, ethical approvals and access conditions.

## Author contributions

Fengkai Liu developed the code. Xiyuan Cui conducted the literature review.

