## Supplementary Information for "Memory-guided soft clustering for efficient single-cell integration with HarmonyEMA"

Correspondence: Fengkai Liu, kkaadd007@outlook.com


29 November 2026

#### Supplementary Note 1 Evidence and analysis units

The current-version analysis contains 102 fits: 24 large-scale fits, 72 HLCA-core component-screen fits and six Tabula Sapiens 2.0 fits. The 36-run selected endpoint table is a subset and is not counted as new work. HLCA core and full overlap biologically. Three seeds characterize optimization and execution variation, not three independent cohorts. No significance or noninferiority tests were applied.

Every recovered research source is retained in the author workspace with a SHA-256 manifest. Derived fit rows carry source archive and member identities. A check against the archived fit_result.json records confirmed the analyzed current-version elapsed times and work counts. The matched experimental source package was checked file by file against its package tree. These checks validate transcription and artifact identity; they do not rerun integration or establish absolute hardware performance.

#### Supplementary Note 2 Interpreting component controls

The component screen varies public interface controls, rather than independently removing every internal mechanism. Coordinate transport, drift attenuation and responsibility finalization are implemented in the verified source, but no isolated knockout for those mechanisms is present in this screen. The retained Harmony backend and independently installed official package must both be reported because they produce the same saved full-embedding hashes for each seed while showing different elapsed times.

Some requested parameter values lead to identical effective behavior. The full default, explicit soft batch 8192, requested soft peak 0.1 and requested soft peak 0.2 share the same saved embedding hash within each seed. The strict inner threshold and disabled-inner-stop settings also share outputs. Such groups cannot support causal claims from elapsed-time differences alone. Supplementary Table 11 lists all nine equal-output groups; Tables 8-10 provide the corresponding run results and controls.

#### Supplementary Note 3 Native stopping and numerical trajectories

The inherited outer rule uses signed relative improvement. A sufficiently small improvement, zero improvement or an objective increase can satisfy the rule. Therefore native_stop_satisfied records a code-defined stopping event, not mathematical convergence or biological stability. Official Harmony v2.0.5 checks its inner moving-window rule only after a zero-based epoch index greater than three; the tested cap of four prevents that inner check. The full EMA method can check its objective-plus-center-residual criterion from the second epoch.

Tabula Sapiens 2.0 uses one analyzed fit per method and seed. Supplementary Table 3 lists run-level timing, native stopping and work counts. Supplementary Fig. 2 distinguishes ordinary soft epochs from additional finalization sweeps.

#### Supplementary Note 4 Earlier research outcomes

Prior reports record a 47.78% time reduction for 500,000 OneK1K cells, 29.61% for two million HLCA-full cells and 26.69% for 90,261 GSE194122 cells. Corresponding reported ARI differences were +0.00631, -0.01573 and +0.00419. These results extend the archived application range but are available here as rounded report summaries rather than recovered current-version per-fit endpoint tables. They are not pooled with the directly reconstructed primary records.

Historical GSE194122 experiments include a legacy research implementation, fixed-budget comparisons, additional panel metrics and full-cell graph metrics. Their original archives and reports are retained by the authors; the 30 full-cell graph metric rows are provided separately in Supplementary Table 18. The archived GSE194122 advantage report describes another research-backend series of 216 fixed-budget fits. These earlier versions and budget experiments support the development history; they are not relabeled as additional current-version or independent-cohort validation.

The earlier convergence discussion reports that EMA more consistently met the native stopping criterion within the specified budgets for GSE194122 and two-million-cell HLCA. Raw endpoint records for those current-version report summaries were not recovered in the assembled evidence, so these observations remain historical context rather than additional independently recompiled convergence counts.

#### Supplementary Note 5 Reproducibility and materials

The numerical data supporting this manuscript are provided in Supplementary Tables 5-18. Tables 5-9 contain the current-version seed-level timings, work counts and quality measurements; Tables 10-14 contain controls, equal-output groups and summaries. Tables 15-17 document the expression input identities, software identities and Figure 6 annotation categories. Additional report-level and legacy evidence is labeled separately in Tables 4 and 18. Original expression inputs, complete fitted embeddings, run logs, source code and offline benchmark scripts remain in the author research archive; the source code and reproducibility materials are planned for public release after publication of this article as stated in the main manuscript. Public expression inputs can be reacquired through the identifiers in Table 15.

The preparation pipeline uses reference labels for sampling the PCA reference and evaluation panel. These labels are not passed to the Harmony objective or stopping rules. Evaluation cells are part of the PCA reference and are not held out. Fixed-panel comparisons control cell composition across methods, seeds and nested scales; they do not measure generalization to a previously unseen dataset.

#### Supplementary Note 6 Reading the numerical tables

L01-L24 identify the large-scale runs, C01-C72 the component screen, and T01-T06 the Tabula Sapiens 2.0 runs. The 36 primary endpoints contain 24 L runs, six C runs and six $T$ runs; the C endpoints also appear in the component tables and are counted once. $H$ denotes official Harmony v2.0.5 and $E$ full harmonyEMA v0.3.0.9002. Quality values are printed to eight decimal places where practical; summaries use the retained unrounded records. *n*.a. indicates not recorded or not applicable. Tables 5-14 support current timing, work and quality figures; Table 17 documents Figure 6 categories. Table 18 retains a separately labeled legacy protocol.

### Supplementary Table 1. Default settings and input covariates

| Parameter | Setting |
| --- | --- |
| PCA dimensions / clusters | 30 / 100 |
| Seeds / computational threads | 1, 2, 3 / 1 |
| Outer / inner maximum | 10 / 4 |
| Outer / inner threshold | 0.01 / 0.001 |
| Diversity strength / soft width | 2 / 0.1 |
| Ridge / alpha | Automatic / 0.2 |
| Harmony initialization iterations | 10 |
| HarmonyEMA initialization epochs | 5 |
| Soft schedule / floor | Continuous cosine / 0.1 |
| EMA-only half-life lower bound | One quarter pass at peak rate; cross-round attenuation is separate |
| OneK1K batch key / levels | pool_number / 75 |
| HLCA full batch key / levels | dataset / 48 |
| HLCA core batch key / levels | dataset / 14 |
| Tabula Sapiens batch key / levels | donor_id / 24 |
| Tabula tissue key | tissue_in_publication; diagnostic, not batch covariate |

The soft batch and peak follow the release-specific empirical laws and memory safeguard described in Methods. Requested parameters and effective values are distinguished in Supplementary Table 10.

### Supplementary Table 2. Complete component screen

| Setting | Time (s) mean ± SD | Outer mean | ARI | Batch ASW | Macro purity |
|---|---|---|---|---|---|
| combo_floor0_tol01 | 448.6 ± 86.1 | 5.67 | 0.6108 | 0.7921 | 0.4845 |
| constant_schedule | 413.9 ± 9.2 | 5.00 | 0.6221 | 0.7915 | 0.4868 |
| fork_harmony | 395.5 ± 91.9 | 8.33 | 0.6215 | 0.7884 | 0.4807 |
| full_default | 571.3 ± 7.4 | 7.00 | 0.6195 | 0.7915 | 0.4844 |
| init_epochs_1 | 253.5 ± 130.2 | 5.67 | 0.6190 | 0.7908 | 0.4860 |
| init_epochs_10 | 312.4 ± 82.4 | 6.33 | 0.6010 | 0.7918 | 0.4858 |
| init_epochs_3 | 205.2 ± 47.5 | 5.67 | 0.6117 | 0.7896 | 0.4864 |
| init_only | 613.9 ± 90.0 | 7.67 | 0.6246 | 0.7902 | 0.4783 |
| inner_tol_0001 | 308.7 ± 81.8 | 7.00 | 0.6067 | 0.7915 | 0.4846 |
| inner_tol_01 | 545.9 ± 8.9 | 7.00 | 0.6158 | 0.7915 | 0.4844 |
| inner_tol_off | 262.3 ± 4.3 | 7.00 | 0.6067 | 0.7915 | 0.4846 |
| lr_floor_0 | 489.9 ± 108.7 | 5.67 | 0.6193 | 0.7923 | 0.4844 |
| lr_floor_03 | 316.9 ± 53.7 | 7.00 | 0.6220 | 0.7913 | 0.4855 |
| official_harmony | 724.4 ± 108.9 | 8.33 | 0.6215 | 0.7884 | 0.4807 |
| outer_tol_0001 | 768.0 ± 76.3 | 9.33 | 0.6155 | 0.7927 | 0.4843 |
| outer_tol_003 | 242.0 ± 88.3 | 4.67 | 0.6067 | 0.7932 | 0.4864 |
| revival_off | 361.6 ± 174.2 | 7.00 | 0.6168 | 0.7913 | 0.4858 |
| soft_batch_1024 | 281.2 ± 52.6 | 7.00 | 0.6182 | 0.7912 | 0.4852 |
| soft_batch_2048 | 255.0 ± 4.2 | 7.00 | 0.6219 | 0.7916 | 0.4853 |
| soft_batch_8192 | 287.4 ± 59.2 | 7.00 | 0.6195 | 0.7915 | 0.4844 |
| soft_peak_0025 | 447.8 ± 328.6 | 7.00 | 0.6196 | 0.7915 | 0.4837 |
| soft_peak_005 | 255.4 ± 6.4 | 7.00 | 0.6215 | 0.7915 | 0.4840 |
| soft_peak_01 | 364.4 ± 185.2 | 7.00 | 0.6195 | 0.7915 | 0.4844 |
| soft_peak_02 | 293.9 ± 62.6 | 7.00 | 0.6195 | 0.7915 | 0.4844 |

HLCA core, 250,000 cells; three seeds per setting. All 24 settings are retained. Means and sample standard deviations describe algorithmic runs.

### Supplementary Table 3. Tabula Sapiens 2.0 run-level results

| Method | Seed | Time (s) | Outer rounds | Soft epochs | Finalization | Native stop |
| --- | --- | --- | --- | --- | --- | --- |
| HarmonyEMA v0.3.0.9002 | 1 | 1799.707 | 8 | 25 | 8 | Yes |
| HarmonyEMA v0.3.0.9002 | 2 | 2322.536 | 10 | 39 | 10 | Yes |
| HarmonyEMA v0.3.0.9002 | 3 | 1465.973 | 9 | 35 | 9 | Yes |
| Harmony v2.0.5 | 1 | 3177.957 | 9 | 36 | 0 | Yes |
| Harmony v2.0.5 | 2 | 4037.517 | 10 | 40 | 0 | No |
| Harmony v2.0.5 | 3 | 1795.566 | 9 | 36 | 0 | Yes |

One analyzed run per method for seeds 1, 2 and 3. Timing includes initialization, clustering, correction and any finalization. Native stopping records attainment of the package-defined numerical rule. Assignment scans equal ordinary soft epochs plus finalization sweeps and do not count all full-data operations.

#### Supplementary Table 4. Earlier reported endpoints

| Earlier setting | Harmony (s) | EMA (s) | Reduction (%) | ARI difference |
| --- | --- | --- | --- | --- |
| onek1k 500,000 | 309.68 | 161.72 | 47.78 | +0.00631 |
| hlca_full 2,000,000 | 3900.96 | 2745.90 | 29.61 | -0.01573 |
| GSE194122 90,261 | 17.37 | 12.73 | 26.69 | +0.00419 |

Rounded values transcribed from the retained 28 November 2026 report. These report-level outcomes are separate from the current-version per-fit tables and do not add fits to the count of 102.

#### Supplementary Table 5. Primary endpoint timings and stopping

All 36 primary endpoint fits. $H$: independently installed official Harmony v2.0.5; $E$: full harmonyEMA v0.3.0.9002. L identifies the large-scale protocol, C the HLCA-core component protocol, and $T$ the Tabula Sapiens 2.0 protocol. Times include initialization, clustering, correction and finalization. Protocols and native stopping are defined in Methods. The six C runs also occur in Tables 8-9 and are not additional fits.

| Run | Dataset | Cells | Method | Seed | Time (s) | Outer | Soft epochs | Finalization | Native stop |
|---|---|---|---|---|---|---|---|---|---|
| C10 | HLCA core | 250,000 | E | 1 | 573.916 | 7 | 23 | 7 | Yes |
| C11 | HLCA core | 250,000 | E | 2 | 577.036 | 7 | 24 | 7 | Yes |
| C12 | HLCA core | 250,000 | E | 3 | 562.909 | 7 | 24 | 7 | Yes |
| C40 | HLCA core | 250,000 | H | 1 | 598.927 | 7 | 28 | 0 | Yes |
| C41 | HLCA core | 250,000 | H | 2 | 780.330 | 9 | 36 | 0 | Yes |
| C42 | HLCA core | 250,000 | H | 3 | 794.020 | 9 | 36 | 0 | Yes |
| L01 | HLCA full | 250,000 | E | 1 | 369.309 | 6 | 23 | 6 | Yes |
| L02 | HLCA full | 250,000 | E | 2 | 371.400 | 6 | 23 | 6 | Yes |
| L03 | HLCA full | 250,000 | E | 3 | 718.060 | 6 | 24 | 6 | Yes |
| L04 | HLCA full | 250,000 | H | 1 | 837.545 | 7 | 28 | 0 | Yes |
| L05 | HLCA full | 250,000 | H | 2 | 759.471 | 7 | 28 | 0 | Yes |
| L06 | HLCA full | 250,000 | H | 3 | 652.258 | 7 | 28 | 0 | Yes |
| L07 | HLCA full | 500,000 | E | 1 | 538.072 | 5 | 20 | 5 | Yes |
| L08 | HLCA full | 500,000 | E | 2 | 497.639 | 5 | 20 | 5 | Yes |
| L09 | HLCA full | 500,000 | E | 3 | 1542.365 | 6 | 23 | 6 | Yes |
| L10 | HLCA full | 500,000 | H | 1 | 679.981 | 7 | 28 | 0 | Yes |
| L11 | HLCA full | 500,000 | H | 2 | 761.612 | 7 | 28 | 0 | Yes |
| L12 | HLCA full | 500,000 | H | 3 | 1699.875 | 8 | 32 | 0 | Yes |
| L13 | HLCA full | 1,000,000 | E | 1 | 1870.564 | 7 | 26 | 7 | Yes |
| L14 | HLCA full | 1,000,000 | E | 2 | 1189.722 | 6 | 24 | 6 | Yes |
| L15 | HLCA full | 1,000,000 | E | 3 | 1185.695 | 6 | 24 | 6 | Yes |
| L16 | HLCA full | 1,000,000 | H | 1 | 3090.464 | 7 | 28 | 0 | Yes |
| L17 | HLCA full | 1,000,000 | H | 2 | 1380.318 | 7 | 28 | 0 | Yes |
| L18 | HLCA full | 1,000,000 | H | 3 | 1739.689 | 9 | 36 | 0 | Yes |
| L19 | OneK1K | 1,000,000 | E | 1 | 497.989 | 4 | 12 | 4 | Yes |
| L20 | OneK1K | 1,000,000 | E | 2 | 457.389 | 4 | 16 | 4 | Yes |
| L21 | OneK1K | 1,000,000 | E | 3 | 478.258 | 4 | 16 | 4 | Yes |
| L22 | OneK1K | 1,000,000 | H | 1 | 3404.097 | 10 | 40 | 0 | Yes |
| L23 | OneK1K | 1,000,000 | H | 2 | 899.677 | 8 | 32 | 0 | Yes |
| L24 | OneK1K | 1,000,000 | H | 3 | 1125.555 | 10 | 40 | 0 | Yes |
| T01 | TS 2.0 | 1,136,218 | E | 1 | 1799.707 | 8 | 25 | 8 | Yes |
| T02 | TS 2.0 | 1,136,218 | E | 2 | 2322.536 | 10 | 39 | 10 | Yes |
| T03 | TS 2.0 | 1,136,218 | E | 3 | 1465.973 | 9 | 35 | 9 | Yes |
| T04 | TS 2.0 | 1,136,218 | H | 1 | 3177.957 | 9 | 36 | 0 | Yes |
| T05 | TS 2.0 | 1,136,218 | H | 2 | 4037.517 | 10 | 40 | 0 | No |
| T06 | TS 2.0 | 1,136,218 | H | 3 | 1795.566 | 9 | 36 | 0 | Yes |

#### Supplementary Table 6. Primary endpoint quality measurements

Run identifiers match Table 5. Scores use the shared 8,000-cell evaluation panels. All seven quality measures and the separate tissue-label batch diagnostic are defined in Methods. $n$.a. denotes a diagnostic that was not recorded or not applicable. Values are printed to eight decimal places; displayed summaries and contrasts are rounded independently from the retained measurements.

| Run | ARI | NMI | Type ASW | Batch ASW | Connectivity | Cell purity | Macro purity | Tissue-label batch ASW |
|---|---|---|---|---|---|---|---|---|
| C10 | 0.62887300 | 0.76574336 | 0.54817306 | 0.79143888 | 0.94498935 | 0.73705833 | 0.48188433 | n.a. |
| C11 | 0.63083410 | 0.76671663 | 0.54793657 | 0.79079502 | 0.94451571 | 0.73997500 | 0.48593851 | n.a. |
| C12 | 0.59872948 | 0.75976329 | 0.54788855 | 0.79220158 | 0.94882105 | 0.73902500 | 0.48528888 | n.a. |
| C40 | 0.61889218 | 0.76350645 | 0.54745172 | 0.78902149 | 0.95171988 | 0.73378333 | 0.48067579 | n.a. |
| C41 | 0.62177647 | 0.76175633 | 0.54743236 | 0.78734435 | 0.94385660 | 0.73297500 | 0.48091477 | n.a. |
| C42 | 0.62379485 | 0.76456040 | 0.54889811 | 0.78874758 | 0.94146800 | 0.73347500 | 0.48042640 | n.a. |
| L01 | 0.60905265 | 0.77210571 | 0.54726599 | 0.76075261 | 0.90351122 | 0.75162500 | 0.47766137 | n.a. |
| L02 | 0.63014703 | 0.78113319 | 0.54714263 | 0.76060064 | 0.90073838 | 0.75194167 | 0.47949979 | n.a. |
| L03 | 0.61624750 | 0.77581164 | 0.54678118 | 0.75946594 | 0.90952743 | 0.75206667 | 0.47812803 | n.a. |
| L04 | 0.68699608 | 0.78454035 | 0.54637583 | 0.76064425 | 0.91594673 | 0.74766667 | 0.47696018 | n.a. |
| L05 | 0.62184350 | 0.77290969 | 0.54466110 | 0.75945836 | 0.91360145 | 0.74816667 | 0.47695454 | n.a. |
| L06 | 0.61571322 | 0.76986322 | 0.54610325 | 0.76068303 | 0.91152764 | 0.74920000 | 0.47691348 | n.a. |
| L07 | 0.61878285 | 0.78032799 | 0.54648516 | 0.76089269 | 0.90234179 | 0.75420000 | 0.48121170 | n.a. |
| L08 | 0.61949772 | 0.78085305 | 0.54746065 | 0.76086135 | 0.90767604 | 0.75450833 | 0.48108971 | n.a. |
| L09 | 0.66589775 | 0.78078532 | 0.54657274 | 0.76148637 | 0.91006282 | 0.75105000 | 0.47833779 | n.a. |
| L10 | 0.61633338 | 0.77779594 | 0.54552836 | 0.76009760 | 0.91207157 | 0.74824167 | 0.47812552 | n.a. |
| L11 | 0.66638557 | 0.78262435 | 0.54668927 | 0.76147609 | 0.90261685 | 0.75009167 | 0.47593737 | n.a. |
| L12 | 0.67314243 | 0.77823676 | 0.54440453 | 0.76347913 | 0.90212553 | 0.74704167 | 0.47651945 | n.a. |
| L13 | 0.61348658 | 0.77695933 | 0.54566224 | 0.76129366 | 0.90016601 | 0.75113333 | 0.47943886 | n.a. |
| L14 | 0.67200121 | 0.78502533 | 0.54591222 | 0.76228383 | 0.90198578 | 0.75161667 | 0.47923475 | n.a. |
| L15 | 0.61707256 | 0.77628932 | 0.54676567 | 0.76313859 | 0.90447074 | 0.75240833 | 0.47980453 | n.a. |
| L16 | 0.60725990 | 0.77376556 | 0.54636620 | 0.76159174 | 0.89392188 | 0.74760833 | 0.47386366 | n.a. |
| L17 | 0.67967868 | 0.78347980 | 0.54661029 | 0.76221084 | 0.89160337 | 0.74862500 | 0.47582634 | n.a. |
| L18 | 0.64172549 | 0.77209049 | 0.54518221 | 0.76364029 | 0.89656498 | 0.74305000 | 0.47098725 | n.a. |
| L19 | 0.46817273 | 0.65132787 | 0.54589030 | 0.81829416 | 0.96279396 | 0.72913333 | 0.61561511 | n.a. |
| L20 | 0.47926519 | 0.65773266 | 0.54572101 | 0.81783485 | 0.96245828 | 0.72910000 | 0.61672297 | n.a. |
| L21 | 0.46851166 | 0.65563976 | 0.54573156 | 0.81697305 | 0.96238456 | 0.72905000 | 0.61040609 | n.a. |
| L22 | 0.50071719 | 0.66985852 | 0.54579646 | 0.81820516 | 0.96134741 | 0.72794167 | 0.61395619 | n.a. |
| L23 | 0.50195841 | 0.67301050 | 0.54569736 | 0.81822182 | 0.96184278 | 0.72779167 | 0.61276633 | n.a. |
| L24 | 0.49985001 | 0.66936502 | 0.54539084 | 0.81911050 | 0.96212378 | 0.72753333 | 0.61310968 | n.a. |
| T01 | 0.54762970 | 0.72328880 | 0.48421815 | 0.77262340 | 0.73201951 | 0.59997500 | 0.20494607 | 0.80428153 |
| T02 | 0.54830329 | 0.72463354 | 0.48428879 | 0.77627292 | 0.72668821 | 0.60037500 | 0.20205945 | 0.80430823 |
| T03 | 0.54700147 | 0.72338223 | 0.48484692 | 0.77426887 | 0.73103921 | 0.60099167 | 0.20337354 | 0.80477529 |
| T04 | 0.54613704 | 0.72077402 | 0.48248595 | 0.77470378 | 0.73040250 | 0.59466667 | 0.19983227 | 0.80429761 |
| T05 | 0.54733330 | 0.71838937 | 0.48208825 | 0.77426195 | 0.72826253 | 0.59311667 | 0.19917564 | 0.80340426 |
| T06 | 0.54957533 | 0.72222855 | 0.48307047 | 0.77539300 | 0.73156385 | 0.59500833 | 0.20062422 | 0.80429664 |

#### Supplementary Table 7. Large-scale phase timings and process memory

All 24 large-scale runs. Run identifiers match Table 5. Recorded observation overhead is subtracted according to the large-scale protocol; phase times do not necessarily sum to total integration time because wrapper work remains. Process memory includes the R process and observation snapshots and is not an isolated algorithm workspace measurement. RSS and PSS are reported as recorded, in MiB.

| Run | Initialization (s) | Clustering (s) | Correction (s) | Observed call (s) | Excluded observation (s) | Peak RSS (MiB) | Peak PSS (MiB) |
|---|---|---|---|---|---|---|---|
| L01 | 3.439 | 77.138 | 286.173 | 373.552 | 4.243 | 1220.199 | 1252.979 |
| L02 | 3.537 | 77.458 | 287.893 | 375.897 | 4.497 | 1258.223 | 1253.072 |
| L03 | 6.227 | 138.850 | 568.855 | 727.061 | 9.001 | 1257.961 | 1252.814 |
| L04 | 19.521 | 140.357 | 673.357 | 849.175 | 11.630 | 1302.914 | 1297.635 |
| L05 | 19.213 | 127.027 | 609.134 | 769.512 | 10.041 | 1272.711 | 1298.551 |
| L06 | 11.363 | 109.174 | 528.510 | 661.866 | 9.608 | 1302.941 | 1297.689 |
| L07 | 7.600 | 109.498 | 417.002 | 542.916 | 4.844 | 2269.539 | 2264.392 |
| L08 | 4.631 | 96.840 | 393.594 | 502.459 | 4.820 | 2280.363 | 2275.218 |
| L09 | 10.242 | 298.510 | 1228.251 | 1558.754 | 16.389 | 2384.336 | 2379.477 |
| L10 | 32.979 | 113.937 | 529.912 | 687.282 | 7.301 | 2348.535 | 2343.270 |
| L11 | 32.745 | 131.274 | 594.552 | 769.582 | 7.970 | 2300.125 | 2294.862 |
| L12 | 30.672 | 294.250 | 1369.527 | 1720.047 | 20.172 | 2432.656 | 2427.667 |
| L13 | 15.174 | 367.710 | 1482.373 | 1888.160 | 17.596 | 4630.246 | 4625.105 |
| L14 | 9.543 | 219.657 | 957.156 | 1200.417 | 10.695 | 4401.324 | 4396.175 |
| L15 | 9.680 | 230.944 | 941.748 | 1196.555 | 10.860 | 4401.297 | 4396.163 |
| L16 | 48.663 | 493.342 | 2544.411 | 3125.511 | 35.047 | 4340.492 | 4335.206 |
| L17 | 33.069 | 223.254 | 1121.717 | 1394.855 | 14.537 | 4321.660 | 4316.396 |
| L18 | 31.557 | 284.890 | 1420.875 | 1757.758 | 18.069 | 4341.266 | 4336.009 |
| L19 | 14.742 | 145.852 | 332.295 | 506.240 | 8.251 | 4392.961 | 4387.809 |
| L20 | 9.133 | 151.577 | 293.435 | 465.454 | 8.065 | 4389.102 | 4359.613 |
| L21 | 9.845 | 156.919 | 308.111 | 486.508 | 8.250 | 4392.984 | 4387.846 |
| L22 | 78.648 | 886.651 | 2432.815 | 3460.068 | 55.971 | 4641.180 | 4635.887 |
| L23 | 31.658 | 256.637 | 609.056 | 914.927 | 15.250 | 4641.105 | 4614.994 |
| L24 | 33.224 | 321.650 | 768.373 | 1144.579 | 19.024 | 4652.473 | 4594.831 |

#### Supplementary Table 8. Complete component-screen timings and work counts

All 72 component-screen fits on 250,000 HLCA-core cells, with three seeds for each of 24 configurations. Configurations and effective controls are in Table 10. Assignment scans count ordinary soft epochs plus finalization sweeps and do not represent a complete count of arithmetic work. The full_default and official_harmony rows also contribute to the primary endpoint comparison.

| Run | Configuration | Seed | Time (s) | Outer | Soft epochs | Finalization | Assignment scans | Native stop | Soft revivals |
|---|---|---|---|---|---|---|---|---|---|
| C01 | combo_floor0_tol01 | 1 | 547.975 | 7 | 15 | 7 | 22 | Yes | 0 |
| C02 | combo_floor0_tol01 | 2 | 401.834 | 5 | 11 | 5 | 16 | Yes | 0 |
| C03 | combo_floor0_tol01 | 3 | 395.927 | 5 | 11 | 5 | 16 | Yes | 0 |
| C04 | constant_schedule | 1 | 423.408 | 5 | 16 | 5 | 21 | Yes | 0 |
| C05 | constant_schedule | 2 | 413.207 | 5 | 15 | 5 | 20 | Yes | 0 |
| C06 | constant_schedule | 3 | 405.123 | 5 | 16 | 5 | 21 | Yes | 0 |
| C07 | fork_harmony | 1 | 364.558 | 7 | 28 | 0 | 28 | Yes | n.a. |
| C08 | fork_harmony | 2 | 498.867 | 9 | 36 | 0 | 36 | Yes | n.a. |
| C09 | fork_harmony | 3 | 323.001 | 9 | 36 | 0 | 36 | Yes | n.a. |
| C10 | full_default | 1 | 573.916 | 7 | 23 | 7 | 30 | Yes | 0 |
| C11 | full_default | 2 | 577.036 | 7 | 24 | 7 | 31 | Yes | 0 |
| C12 | full_default | 3 | 562.909 | 7 | 24 | 7 | 31 | Yes | 0 |
| C13 | init_epochs_1 | 1 | 403.780 | 7 | 28 | 7 | 35 | Yes | 0 |
| C14 | init_epochs_1 | 2 | 179.583 | 5 | 16 | 5 | 21 | Yes | 0 |
| C15 | init_epochs_1 | 3 | 177.074 | 5 | 16 | 5 | 21 | Yes | 0 |
| C16 | init_epochs_10 | 1 | 407.178 | 5 | 18 | 5 | 23 | Yes | 0 |
| C17 | init_epochs_10 | 2 | 258.547 | 7 | 24 | 7 | 31 | Yes | 0 |
| C18 | init_epochs_10 | 3 | 271.346 | 7 | 28 | 7 | 35 | Yes | 0 |
| C19 | init_epochs_3 | 1 | 176.830 | 5 | 16 | 5 | 21 | Yes | 0 |
| C20 | init_epochs_3 | 2 | 260.103 | 7 | 27 | 7 | 34 | Yes | 0 |
| C21 | init_epochs_3 | 3 | 178.784 | 5 | 18 | 5 | 23 | Yes | 0 |
| C22 | init_only | 1 | 717.802 | 9 | 36 | 0 | 36 | Yes | n.a. |
| C23 | init_only | 2 | 563.869 | 7 | 28 | 0 | 28 | Yes | n.a. |
| C24 | init_only | 3 | 559.995 | 7 | 28 | 0 | 28 | Yes | n.a. |
| C25 | inner_tol_0001 | 1 | 403.174 | 7 | 28 | 7 | 35 | Yes | 0 |
| C26 | inner_tol_0001 | 2 | 261.911 | 7 | 28 | 7 | 35 | Yes | 0 |
| C27 | inner_tol_0001 | 3 | 260.946 | 7 | 28 | 7 | 35 | Yes | 0 |
| C28 | inner_tol_01 | 1 | 539.135 | 7 | 15 | 7 | 22 | Yes | 0 |
| C29 | inner_tol_01 | 2 | 555.978 | 7 | 16 | 7 | 23 | Yes | 0 |
| C30 | inner_tol_01 | 3 | 542.448 | 7 | 15 | 7 | 22 | Yes | 0 |
| C31 | inner_tol_off | 1 | 261.426 | 7 | 28 | 7 | 35 | Yes | 0 |
| C32 | inner_tol_off | 2 | 266.920 | 7 | 28 | 7 | 35 | Yes | 0 |
| C33 | inner_tol_off | 3 | 258.553 | 7 | 28 | 7 | 35 | Yes | 0 |
| C34 | lr_floor_0 | 1 | 615.243 | 7 | 28 | 7 | 35 | Yes | 0 |
| C35 | lr_floor_0 | 2 | 432.506 | 5 | 20 | 5 | 25 | Yes | 0 |
| C36 | lr_floor_0 | 3 | 421.883 | 5 | 18 | 5 | 23 | Yes | 0 |
| C37 | lr_floor_03 | 1 | 350.545 | 7 | 23 | 7 | 30 | Yes | 0 |
| C38 | lr_floor_03 | 2 | 345.163 | 7 | 24 | 7 | 31 | Yes | 0 |
| C39 | lr_floor_03 | 3 | 255.026 | 7 | 26 | 7 | 33 | Yes | 0 |
| C40 | official_harmony | 1 | 598.927 | 7 | 28 | 0 | 28 | Yes | n.a. |

Continued on next page

| Run | Configuration | Seed | Time (s) | Outer | Soft epochs | Finalization | Assignment scans | Native stop | Soft revivals |
| --- | --- | --- | --- | --- | --- | --- | --- | --- | --- |
| C41 | official_harmony | 2 | 780.330 | 9 | 36 | 0 | 36 | Yes | n.a. |
| C42 | official_harmony | 3 | 794.020 | 9 | 36 | 0 | 36 | Yes | n.a. |
| C43 | outer_tol_0001 | 1 | 727.677 | 9 | 27 | 9 | 36 | Yes | 0 |
| C44 | outer_tol_0001 | 2 | 855.924 | 10 | 32 | 10 | 42 | No | 0 |
| C45 | outer_tol_0001 | 3 | 720.267 | 9 | 28 | 9 | 37 | Yes | 0 |
| C46 | outer_tol_003 | 1 | 343.864 | 4 | 16 | 4 | 20 | Yes | 0 |
| C47 | outer_tol_003 | 2 | 193.364 | 5 | 20 | 5 | 25 | Yes | 0 |
| C48 | outer_tol_003 | 3 | 188.750 | 5 | 20 | 5 | 25 | Yes | 0 |
| C49 | revival_off | 1 | 562.716 | 7 | 22 | 7 | 29 | Yes | 0 |
| C50 | revival_off | 2 | 261.091 | 7 | 26 | 7 | 33 | Yes | 0 |
| C51 | revival_off | 3 | 261.015 | 7 | 26 | 7 | 33 | Yes | 0 |
| C52 | soft_batch_1024 | 1 | 341.491 | 7 | 22 | 7 | 29 | Yes | 0 |
| C53 | soft_batch_1024 | 2 | 258.017 | 7 | 24 | 7 | 31 | Yes | 0 |
| C54 | soft_batch_1024 | 3 | 244.214 | 7 | 24 | 7 | 31 | Yes | 0 |
| C55 | soft_batch_2048 | 1 | 254.858 | 7 | 24 | 7 | 31 | Yes | 0 |
| C56 | soft_batch_2048 | 2 | 259.270 | 7 | 26 | 7 | 33 | Yes | 0 |
| C57 | soft_batch_2048 | 3 | 250.957 | 7 | 26 | 7 | 33 | Yes | 0 |
| C58 | soft_batch_8192 | 1 | 251.100 | 7 | 23 | 7 | 30 | Yes | 0 |
| C59 | soft_batch_8192 | 2 | 355.648 | 7 | 24 | 7 | 31 | Yes | 0 |
| C60 | soft_batch_8192 | 3 | 255.378 | 7 | 24 | 7 | 31 | Yes | 0 |
| C61 | soft_peak_0025 | 1 | 827.209 | 7 | 25 | 7 | 32 | Yes | 0 |
| C62 | soft_peak_0025 | 2 | 258.498 | 7 | 26 | 7 | 33 | Yes | 0 |
| C63 | soft_peak_0025 | 3 | 257.556 | 7 | 25 | 7 | 32 | Yes | 0 |
| C64 | soft_peak_005 | 1 | 256.683 | 7 | 23 | 7 | 30 | Yes | 0 |
| C65 | soft_peak_005 | 2 | 261.031 | 7 | 25 | 7 | 32 | Yes | 0 |
| C66 | soft_peak_005 | 3 | 248.508 | 7 | 26 | 7 | 33 | Yes | 0 |
| C67 | soft_peak_01 | 1 | 578.289 | 7 | 23 | 7 | 30 | Yes | 0 |
| C68 | soft_peak_01 | 2 | 259.458 | 7 | 24 | 7 | 31 | Yes | 0 |
| C69 | soft_peak_01 | 3 | 255.528 | 7 | 24 | 7 | 31 | Yes | 0 |
| C70 | soft_peak_02 | 1 | 366.106 | 7 | 23 | 7 | 30 | Yes | 0 |
| C71 | soft_peak_02 | 2 | 256.141 | 7 | 24 | 7 | 31 | Yes | 0 |
| C72 | soft_peak_02 | 3 | 259.348 | 7 | 24 | 7 | 31 | Yes | 0 |

#### Supplementary Table 9. Complete component-screen quality measurements

All 72 component-screen fits, using the run identifiers in Table 8 and the same HLCA-core 8,000-cell panel. Quality definitions are in Methods. All configurations and all seeds are included; these records are not independent biological replicates.

| Run | ARI | NMI | Type ASW | Batch ASW | Connectivity | Cell purity | Macro purity |
| --- | --- | --- | --- | --- | --- | --- | --- |
| C01 | 0.59679558 | 0.76092507 | 0.54873479 | 0.79098442 | 0.94857197 | 0.73712500 | 0.48242951 |
| C02 | 0.63336949 | 0.76866405 | 0.54892918 | 0.79221740 | 0.94550848 | 0.74149167 | 0.48604801 |
| C03 | 0.60217101 | 0.76304064 | 0.54878381 | 0.79320784 | 0.94655068 | 0.74075000 | 0.48490764 |
| C04 | 0.62904814 | 0.77069605 | 0.54953597 | 0.79171815 | 0.94902941 | 0.74120833 | 0.48638393 |
| C05 | 0.61304205 | 0.76513394 | 0.54885484 | 0.79074955 | 0.94220619 | 0.74213333 | 0.48716291 |
| C06 | 0.62435565 | 0.76814610 | 0.54928625 | 0.79209230 | 0.94509312 | 0.74166667 | 0.48673570 |
| C07 | 0.61889218 | 0.76350645 | 0.54745172 | 0.78902149 | 0.95171988 | 0.73378333 | 0.48067579 |
| C08 | 0.62177647 | 0.76175633 | 0.54743236 | 0.78734435 | 0.94385660 | 0.73297500 | 0.48091477 |
| C09 | 0.62379485 | 0.76456040 | 0.54889811 | 0.78874758 | 0.94146800 | 0.73347500 | 0.48042640 |
| C10 | 0.62887300 | 0.76574336 | 0.54817306 | 0.79143888 | 0.94498935 | 0.73705833 | 0.48188433 |
| C11 | 0.63083410 | 0.76671663 | 0.54793657 | 0.79079502 | 0.94451571 | 0.73997500 | 0.48593851 |
| C12 | 0.59872948 | 0.75976329 | 0.54788855 | 0.79220158 | 0.94882105 | 0.73902500 | 0.48528888 |
| C13 | 0.60018989 | 0.75870408 | 0.54715018 | 0.79092985 | 0.94460410 | 0.73857500 | 0.48451505 |
| C14 | 0.63295238 | 0.76806281 | 0.54837843 | 0.78968282 | 0.94146972 | 0.74053333 | 0.48521858 |
| C15 | 0.62381513 | 0.76588170 | 0.54952648 | 0.79184068 | 0.94940476 | 0.74273333 | 0.48818047 |
| C16 | 0.60043345 | 0.76405495 | 0.54926700 | 0.79393510 | 0.94447517 | 0.74099167 | 0.48670570 |
| C17 | 0.60236195 | 0.76175624 | 0.54780745 | 0.79059777 | 0.94469565 | 0.73916667 | 0.48545377 |
| C18 | 0.60026938 | 0.76076184 | 0.54811598 | 0.79101379 | 0.94445991 | 0.73885833 | 0.48516783 |
| C19 | 0.63946399 | 0.77254270 | 0.54913113 | 0.79120889 | 0.94275756 | 0.74064167 | 0.48592902 |
| C20 | 0.59533897 | 0.75796909 | 0.54876623 | 0.78585853 | 0.94791133 | 0.73920000 | 0.48670821 |
| C21 | 0.60032542 | 0.76372236 | 0.54936052 | 0.79182704 | 0.94372363 | 0.74180000 | 0.48660538 |
| C22 | 0.62527695 | 0.76379939 | 0.54752462 | 0.79107137 | 0.94148344 | 0.73128333 | 0.47738598 |
| C23 | 0.62281873 | 0.76281513 | 0.54836743 | 0.78941755 | 0.94801210 | 0.73451667 | 0.47961607 |
| C24 | 0.62571082 | 0.76583561 | 0.54776958 | 0.78998062 | 0.94338795 | 0.73164167 | 0.47801486 |
| C25 | 0.59244221 | 0.75833852 | 0.54827908 | 0.79140843 | 0.94435744 | 0.73710833 | 0.48204896 |
| C26 | 0.63192382 | 0.76672008 | 0.54791771 | 0.79074286 | 0.94451571 | 0.73994167 | 0.48604978 |
| C27 | 0.59586023 | 0.75770464 | 0.54787856 | 0.79220559 | 0.94926264 | 0.73912500 | 0.48568866 |
| C28 | 0.61825617 | 0.76432644 | 0.54818922 | 0.79122421 | 0.94839957 | 0.73675833 | 0.48210744 |
| C29 | 0.63118618 | 0.76675446 | 0.54795654 | 0.79104350 | 0.94549059 | 0.73986667 | 0.48567266 |
| C30 | 0.59803502 | 0.76096284 | 0.54792332 | 0.79231663 | 0.94903037 | 0.73910000 | 0.48541285 |
| C31 | 0.59244221 | 0.75833852 | 0.54827908 | 0.79140843 | 0.94435744 | 0.73710833 | 0.48204896 |
| C32 | 0.63192382 | 0.76672008 | 0.54791771 | 0.79074286 | 0.94451571 | 0.73994167 | 0.48604978 |
| C33 | 0.59586023 | 0.75770464 | 0.54787856 | 0.79220559 | 0.94926264 | 0.73912500 | 0.48568866 |
| C34 | 0.60634851 | 0.76154217 | 0.54877092 | 0.79098996 | 0.94883169 | 0.73713333 | 0.48218503 |
| C35 | 0.62957247 | 0.76747452 | 0.54921684 | 0.79247475 | 0.94607398 | 0.74212500 | 0.48625036 |
| C36 | 0.62210023 | 0.76609932 | 0.54879298 | 0.79330929 | 0.94658017 | 0.74054167 | 0.48484619 |
| C37 | 0.61385763 | 0.76360938 | 0.54832399 | 0.79200063 | 0.94616872 | 0.73820000 | 0.48327802 |
| C38 | 0.63303035 | 0.76716955 | 0.54787898 | 0.79009849 | 0.94107734 | 0.74048333 | 0.48684107 |
| C39 | 0.61900624 | 0.76593762 | 0.54823328 | 0.79180520 | 0.94490260 | 0.73955000 | 0.48628855 |
| C40 | 0.61889218 | 0.76350645 | 0.54745172 | 0.78902149 | 0.95171988 | 0.73378333 | 0.48067579 |
| C41 | 0.62177647 | 0.76175633 | 0.54743236 | 0.78734435 | 0.94385660 | 0.73297500 | 0.48091477 |
| C42 | 0.62379485 | 0.76456040 | 0.54889811 | 0.78874758 | 0.94146800 | 0.73347500 | 0.48042640 |

Continued on next page

| Run | ARI | NMI | Type ASW | Batch ASW | Connectivity | Cell purity | Macro purity |
| --- | --- | --- | --- | --- | --- | --- | --- |
| C43 | 0.62882577 | 0.76564831 | 0.54776734 | 0.79136542 | 0.94477493 | 0.73628333 | 0.48155580 |
| C44 | 0.62968654 | 0.76603778 | 0.54723412 | 0.79457443 | 0.94516190 | 0.73957500 | 0.48620346 |
| C45 | 0.58797433 | 0.76017513 | 0.54740068 | 0.79227188 | 0.94884596 | 0.73819167 | 0.48522109 |
| C46 | 0.60610945 | 0.76434468 | 0.54993861 | 0.79542795 | 0.94702584 | 0.74245000 | 0.48592594 |
| C47 | 0.59944526 | 0.76240415 | 0.54894001 | 0.79158485 | 0.94677959 | 0.74199167 | 0.48693527 |
| C48 | 0.61441718 | 0.76478531 | 0.54886313 | 0.79272056 | 0.94914674 | 0.74121667 | 0.48639712 |
| C49 | 0.61925783 | 0.76446060 | 0.54801612 | 0.79210111 | 0.94844702 | 0.73722500 | 0.48290165 |
| C50 | 0.63355325 | 0.77003436 | 0.54833781 | 0.78967641 | 0.94803221 | 0.73890833 | 0.48725304 |
| C51 | 0.59761407 | 0.76021668 | 0.54836990 | 0.79203105 | 0.94748909 | 0.73910833 | 0.48715352 |
| C52 | 0.61833342 | 0.76287169 | 0.54926417 | 0.79120137 | 0.94575381 | 0.73865833 | 0.48289336 |
| C53 | 0.60498972 | 0.75992935 | 0.54767360 | 0.79080588 | 0.94563582 | 0.73935000 | 0.48552701 |
| C54 | 0.63124767 | 0.76676855 | 0.54777128 | 0.79161079 | 0.94936169 | 0.74029167 | 0.48714687 |
| C55 | 0.61856353 | 0.76437017 | 0.54824238 | 0.79225059 | 0.94702180 | 0.73850000 | 0.48307097 |
| C56 | 0.63055100 | 0.76675181 | 0.54747703 | 0.79107711 | 0.94472300 | 0.73950000 | 0.48571280 |
| C57 | 0.61669089 | 0.76337729 | 0.54768525 | 0.79151365 | 0.94549464 | 0.74019167 | 0.48713727 |
| C58 | 0.62887300 | 0.76574336 | 0.54817306 | 0.79143888 | 0.94498935 | 0.73705833 | 0.48188433 |
| C59 | 0.63083410 | 0.76671663 | 0.54793657 | 0.79079502 | 0.94451571 | 0.73997500 | 0.48593851 |
| C60 | 0.59872948 | 0.75976329 | 0.54788855 | 0.79220158 | 0.94882105 | 0.73902500 | 0.48528888 |
| C61 | 0.60032507 | 0.76116561 | 0.54833734 | 0.79093629 | 0.94650938 | 0.73622500 | 0.48186614 |
| C62 | 0.62778298 | 0.76510493 | 0.54793631 | 0.79114876 | 0.94651282 | 0.73829167 | 0.48432946 |
| C63 | 0.63076202 | 0.76735679 | 0.54775868 | 0.79238249 | 0.94875305 | 0.73835000 | 0.48485477 |
| C64 | 0.63001282 | 0.76598587 | 0.54829639 | 0.79084485 | 0.94801668 | 0.73675000 | 0.48219214 |
| C65 | 0.63215636 | 0.76695191 | 0.54793289 | 0.79135723 | 0.94544427 | 0.73915833 | 0.48497206 |
| C66 | 0.60234602 | 0.76099961 | 0.54789049 | 0.79224222 | 0.94875305 | 0.73881667 | 0.48498140 |
| C67 | 0.62887300 | 0.76574336 | 0.54817306 | 0.79143888 | 0.94498935 | 0.73705833 | 0.48188433 |
| C68 | 0.63083410 | 0.76671663 | 0.54793657 | 0.79079502 | 0.94451571 | 0.73997500 | 0.48593851 |
| C69 | 0.59872948 | 0.75976329 | 0.54788855 | 0.79220158 | 0.94882105 | 0.73902500 | 0.48528888 |
| C70 | 0.62887300 | 0.76574336 | 0.54817306 | 0.79143888 | 0.94498935 | 0.73705833 | 0.48188433 |
| C71 | 0.63083410 | 0.76671663 | 0.54793657 | 0.79079502 | 0.94451571 | 0.73997500 | 0.48593851 |
| C72 | 0.59872948 | 0.75976329 | 0.54788855 | 0.79220158 | 0.94882105 | 0.73902500 | 0.48528888 |

#### Supplementary Table 10. Requested configurations and effective soft-update controls

Frozen public-interface configurations. harmony denotes official Harmony v2.0.5; harmonyEMA denotes v0.3.0.9002. Default options use the shared settings in Table 1 and Methods. Effective soft controls are derived from the frozen source; final partial batches have a size adjustment. Non-EMA backends have $n$.a. in the soft-stage fields. Different requested values can produce the same effective update.

| Configuration | Package / backend | Requested change | Soft batch | Requested or empirical peak | Quarter-pass peak bound | Effective peak | Floor ratio |
| --- | --- | --- | --- | --- | --- | --- | --- |
| combo_floor0_tol01 | harmonyEMA / emeans | emeans.lr.floor=0; epsilon.cluster=0.01 | 8192 | 1.0000000000 | 0.0868473235 | 0.0868473235 | 0.000 |
| constant_schedule | harmonyEMA / emeans | emeans.schedule=constant | 8192 | 1.0000000000 | 0.0868473235 | 0.0868473235 | 0.100 |
| fork_harmony | harmonyEMA / harmony | Default options | n.a. | n.a. | n.a. | n.a. | n.a. |
| full_default | harmonyEMA / emeans | Default options | 8192 | 1.0000000000 | 0.0868473235 | 0.0868473235 | 0.100 |
| init_epochs_1 | harmonyEMA / emeans | emeans.epochs=1 | 8192 | 1.0000000000 | 0.0868473235 | 0.0868473235 | 0.100 |
| init_epochs_10 | harmonyEMA / emeans | emeans.epochs=10 | 8192 | 1.0000000000 | 0.0868473235 | 0.0868473235 | 0.100 |
| init_epochs_3 | harmonyEMA / emeans | emeans.epochs=3 | 8192 | 1.0000000000 | 0.0868473235 | 0.0868473235 | 0.100 |
| init_only | harmonyEMA / emeans_init | Default options | n.a. | n.a. | n.a. | n.a. | n.a. |
| inner_tol_0001 | harmonyEMA / emeans | epsilon.cluster=0.0001 | 8192 | 1.0000000000 | 0.0868473235 | 0.0868473235 | 0.100 |
| inner_tol_01 | harmonyEMA / emeans | epsilon.cluster=0.01 | 8192 | 1.0000000000 | 0.0868473235 | 0.0868473235 | 0.100 |
| inner_tol_off | harmonyEMA / emeans | epsilon.cluster=0 | 8192 | 1.0000000000 | 0.0868473235 | 0.0868473235 | 0.100 |
| lr_floor_0 | harmonyEMA / emeans | emeans.lr.floor=0 | 8192 | 1.0000000000 | 0.0868473235 | 0.0868473235 | 0.000 |
| lr_floor_03 | harmonyEMA / emeans | emeans.lr.floor=0.3 | 8192 | 1.0000000000 | 0.0868473235 | 0.0868473235 | 0.300 |
| official_harmony | harmony / harmony | Default options | n.a. | n.a. | n.a. | n.a. | n.a. |
| outer_tol_0001 | harmonyEMA / emeans | epsilon.harmony=0.001 | 8192 | 1.0000000000 | 0.0868473235 | 0.0868473235 | 0.100 |
| outer_tol_003 | harmonyEMA / emeans | epsilon.harmony=0.03 | 8192 | 1.0000000000 | 0.0868473235 | 0.0868473235 | 0.100 |
| revival_off | harmonyEMA / emeans | emeans.revive.interval=0 | 8192 | 1.0000000000 | 0.0868473235 | 0.0868473235 | 0.100 |
| soft_batch_1024 | harmonyEMA / emeans | emeans.soft.batch.size=1024 | 1024 | 0.1621427631 | 0.0112922815 | 0.0112922815 | 0.100 |
| soft_batch_2048 | harmonyEMA / emeans | emeans.soft.batch.size=2048 | 2048 | 0.3025690947 | 0.0224570474 | 0.0224570474 | 0.100 |
| soft_batch_8192 | harmonyEMA / emeans | emeans.soft.batch.size=8192 | 8192 | 1.0000000000 | 0.0868473235 | 0.0868473235 | 0.100 |

Continued on next page

| Configuration | Package / backend | Requested change | Soft batch | Requested or empirical peak | Quarter-pass peak bound | Effective peak | Floor ratio |
| --- | --- | --- | --- | --- | --- | --- | --- |
| soft_peak_0025 | harmonyEMA / emeans | emeans.learning.rate=0.025 | 8192 | 0.0250000000 | 0.0868473235 | 0.0250000000 | 0.100 |
| soft_peak_005 | harmonyEMA / emeans | emeans.learning.rate=0.05 | 8192 | 0.0500000000 | 0.0868473235 | 0.0500000000 | 0.100 |
| soft_peak_01 | harmonyEMA / emeans | emeans.learning.rate=0.1 | 8192 | 0.1000000000 | 0.0868473235 | 0.0868473235 | 0.100 |
| soft_peak_02 | harmonyEMA / emeans | emeans.learning.rate=0.2 | 8192 | 0.2000000000 | 0.0868473235 | 0.0868473235 | 0.100 |

#### Supplementary Table 11. Component configurations with identical saved outputs

All nine equal-output groups detected in the 72-fit screen. Hashes identify the saved full fitted embeddings. Run-level times are in Table 8. Equal outputs under different elapsed times do not establish a benefit of a distinct effective algorithmic treatment.

| Seed | Configurations | Full-embedding SHA-256 | Minimum time (s) | Maximum time (s) |
| --- | --- | --- | --- | --- |
| 1 | fork_harmony; official_harmony | 7fc0f1d70612d4b0bfa5834f9ecc76dfa6e4d6d215225e295f009d3a4bb44b35 | 364.558 | 598.927 |
| 2 | fork_harmony; official_harmony | 6d167ea8e7dafc6c02fe4544a2fe7528136bf9b736cf1ad88f88d6bfe8cf69b0 | 498.867 | 780.330 |
| 3 | fork_harmony; official_harmony | 3c1bc9b50cc2949e206ba4c7e00998b2593c7a3429150caf539c97cd405ef110 | 323.001 | 794.020 |
| 1 | full_default; soft_batch_8192; soft_peak_01; soft_peak_02 | c3e96b7611ce5dd65be3fc5a7ec536dbcb264fdb8e4a374cb4f09c77b1e0281d | 251.100 | 578.289 |
| 2 | full_default; soft_batch_8192; soft_peak_01; soft_peak_02 | 44b3d7bc51fe9cd051f7750bc0ee9735b6c17fa7531607ef5d06a63ab8e38436 | 256.141 | 577.036 |
| 3 | full_default; soft_batch_8192; soft_peak_01; soft_peak_02 | 8fd38256ca7bcf42bd5cd23a0e1a6b50cb459ad8677fe51a1fdad38be09e1ce8 | 255.378 | 562.909 |
| 1 | inner_tol_0001; inner_tol_off | fb56f7391812c20451564f1f47b605482ec1a38deb5f6a31508ea3d158ac5326 | 261.426 | 403.174 |
| 2 | inner_tol_0001; inner_tol_off | 23ab345ce7ef13bbd324d49d5e1b4ff93534c4ae5b1ab8ded94aae3a5dd59c1c | 261.911 | 266.920 |
| 3 | inner_tol_0001; inner_tol_off | 593121b849c20226656fe0163de6b0df1055a68887f3c4d1024069d2b49b9003 | 258.553 | 260.946 |

#### Supplementary Table 12. Endpoint timing and work summaries

Arithmetic means and sample standard deviations over three paired algorithmic seeds. $H$ and $E$ are defined in Table 5. These are descriptive optimization-seed statistics, not independent biological-replicate statistics. Raw endpoint records are in Tables 5-6.

| Setting | Method | Time (s) mean +/- SD | Outer mean +/- SD | Soft epochs mean +/- SD | Finalization mean +/- SD | Native stop / 3 |
| --- | --- | --- | --- | --- | --- | --- |
| HLCA full 250,000 | H | 749.758 +/- 93.025 | 7.000 +/- 0.000 | 28.000 +/- 0.000 | 0.000 +/- 0.000 | 3/3 |
| HLCA full 250,000 | E | 486.256 +/- 200.751 | 6.000 +/- 0.000 | 23.333 +/- 0.577 | 6.000 +/- 0.000 | 3/3 |
| HLCA full 500,000 | H | 1047.156 +/- 566.743 | 7.333 +/- 0.577 | 29.333 +/- 2.309 | 0.000 +/- 0.000 | 3/3 |
| HLCA full 500,000 | E | 859.359 +/- 591.846 | 5.333 +/- 0.577 | 21.000 +/- 1.732 | 5.333 +/- 0.577 | 3/3 |
| HLCA full 1,000,000 | H | 2070.157 +/- 901.697 | 7.667 +/- 1.155 | 30.667 +/- 4.619 | 0.000 +/- 0.000 | 3/3 |
| HLCA full 1,000,000 | E | 1415.327 +/- 394.252 | 6.333 +/- 0.577 | 24.667 +/- 1.155 | 6.333 +/- 0.577 | 3/3 |
| OneK1K 1,000,000 | H | 1809.776 +/- 1385.334 | 9.333 +/- 1.155 | 37.333 +/- 4.619 | 0.000 +/- 0.000 | 3/3 |
| OneK1K 1,000,000 | E | 477.879 +/- 20.303 | 4.000 +/- 0.000 | 14.667 +/- 2.309 | 4.000 +/- 0.000 | 3/3 |
| HLCA core 250,000 | E | 571.287 +/- 7.421 | 7.000 +/- 0.000 | 23.667 +/- 0.577 | 7.000 +/- 0.000 | 3/3 |
| HLCA core 250,000 | H | 724.426 +/- 108.900 | 8.333 +/- 1.155 | 33.333 +/- 4.619 | 0.000 +/- 0.000 | 3/3 |
| TS 2.0 1,136,218 | H | 3003.680 +/- 1131.090 | 9.333 +/- 0.577 | 37.333 +/- 2.309 | 0.000 +/- 0.000 | 2/3 |
| TS 2.0 1,136,218 | E | 1862.739 +/- 431.746 | 9.000 +/- 1.000 | 33.000 +/- 7.211 | 9.000 +/- 1.000 | 3/3 |

#### Supplementary Table 13. Endpoint quality summaries

Arithmetic means and sample standard deviations across the three seeds in Table 6. Metrics are reported separately and do not form a composite score. $H$ and $E$ are defined in Table 5.

| Setting | Method | ARI mean +/- SD | NMI mean +/- SD | Type ASW mean +/- SD | Batch ASW mean +/- SD | Connectivity mean +/- SD | Cell purity mean +/- SD | Macro purity mean +/- SD |
| --- | --- | --- | --- | --- | --- | --- | --- | --- |
| HLCA full 250,000 | H | 0.641518 +/- 0.039505 | 0.775771 +/- 0.007746 | 0.545713 +/- 0.000921 | 0.760262 +/- 0.000696 | 0.913692 +/- 0.002211 | 0.748344 +/- 0.000782 | 0.476943 +/- 0.000025 |
| HLCA full 250,000 | E | 0.618482 +/- 0.010723 | 0.776350 +/- 0.004538 | 0.547063 +/- 0.000252 | 0.760273 +/- 0.000703 | 0.904592 +/- 0.004493 | 0.751878 +/- 0.000228 | 0.478430 +/- 0.000956 |
| HLCA full 500,000 | H | 0.651954 +/- 0.031033 | 0.779552 +/- 0.002670 | 0.545541 +/- 0.001142 | 0.761684 +/- 0.001700 | 0.905605 +/- 0.005606 | 0.748458 +/- 0.001537 | 0.476861 +/- 0.001133 |
| HLCA full 500,000 | E | 0.634726 +/- 0.026998 | 0.780655 +/- 0.000286 | 0.546840 +/- 0.000540 | 0.761080 +/- 0.000352 | 0.906694 +/- 0.003953 | 0.753253 +/- 0.001914 | 0.480213 +/- 0.001625 |
| HLCA full 1,000,000 | H | 0.642888 +/- 0.036223 | 0.776445 +/- 0.006149 | 0.546053 +/- 0.000764 | 0.762481 +/- 0.001051 | 0.894030 +/- 0.002483 | 0.746428 +/- 0.002969 | 0.473559 +/- 0.002434 |
| HLCA full 1,000,000 | E | 0.634187 +/- 0.032797 | 0.779425 +/- 0.004862 | 0.546113 +/- 0.000579 | 0.762239 +/- 0.000923 | 0.902208 +/- 0.002161 | 0.751719 +/- 0.000644 | 0.479493 +/- 0.000289 |
| OneK1K 1,000,000 | H | 0.500842 +/- 0.001060 | 0.670745 +/- 0.001978 | 0.545628 +/- 0.000211 | 0.818512 +/- 0.000518 | 0.961771 +/- 0.000393 | 0.727756 +/- 0.000207 | 0.613277 +/- 0.000612 |
| OneK1K 1,000,000 | E | 0.471983 +/- 0.006309 | 0.654900 +/- 0.003266 | 0.545781 +/- 0.000095 | 0.817701 +/- 0.000671 | 0.962546 +/- 0.000218 | 0.729094 +/- 0.000042 | 0.614248 +/- 0.003373 |
| HLCA core 250,000 | E | 0.619479 +/- 0.017996 | 0.764074 +/- 0.003765 | 0.547999 +/- 0.000152 | 0.791478 +/- 0.000704 | 0.946109 +/- 0.002361 | 0.738686 +/- 0.001488 | 0.484371 +/- 0.002178 |
| HLCA core 250,000 | H | 0.621488 +/- 0.002464 | 0.763274 +/- 0.001416 | 0.547927 +/- 0.000841 | 0.788371 +/- 0.000900 | 0.945681 +/- 0.005364 | 0.733411 +/- 0.000408 | 0.480672 +/- 0.000244 |
| TS 2.0 1,136,218 | H | 0.547682 +/- 0.001745 | 0.720464 +/- 0.001938 | 0.482548 +/- 0.000494 | 0.774786 +/- 0.000570 | 0.730076 +/- 0.001675 | 0.594264 +/- 0.001008 | 0.199877 +/- 0.000725 |
| TS 2.0 1,136,218 | E | 0.547645 +/- 0.000651 | 0.723768 +/- 0.000751 | 0.484451 +/- 0.000344 | 0.774388 +/- 0.001828 | 0.729916 +/- 0.002838 | 0.600447 +/- 0.000512 | 0.203460 +/- 0.001445 |

#### Supplementary Table 14. Quality contrasts shown in Figure 3

Each value is the mean HarmonyEMA score minus the mean official Harmony v2.0.5 score in the original metric units, matching the heatmap in Figure 3. Positive values favor higher HarmonyEMA scores on that measure; the metrics are not standardized. Run-level values and means are in Tables 6 and 13.

| Setting | ARI difference | NMI difference | Type ASW difference | Batch ASW difference | Connectivity difference | Cell purity difference | Macro purity difference |
| --- | --- | --- | --- | --- | --- | --- | --- |
| HLCA full 250,000 | -0.02303521 | 0.00057909 | 0.00134988 | 0.00001118 | -0.00909960 | 0.00353333 | 0.00148700 |
| HLCA full 500,000 | -0.01722769 | 0.00110310 | 0.00129880 | -0.00060414 | 0.00108890 | 0.00479444 | 0.00335229 |
| HLCA full 1,000,000 | -0.00870124 | 0.00297938 | 0.00006048 | -0.00024226 | 0.00817744 | 0.00529167 | 0.00593363 |
| OneK1K 1,000,000 | -0.02885868 | -0.01584458 | 0.00015274 | -0.00081181 | 0.00077428 | 0.00133889 | 0.00097066 |
| HLCA core 250,000 | -0.00200897 | 0.00080003 | 0.00007200 | 0.00310735 | 0.00042721 | 0.00527500 | 0.00369825 |
| TS 2.0 1,136,218 | -0.00003707 | 0.00330421 | 0.00190306 | -0.00039785 | -0.00016065 | 0.00618333 | 0.00358231 |

#### Supplementary Table 15. Public expression input accessions and identities

Version-specific expression inputs used for the current comparisons. Recorded checksums are retained input identifiers, not evidence of a new re-download or re-hash for this manuscript. Data access remains subject to the original collections. GSE194122 is the public accession for the additional reported and legacy experiments in Tables 4 and 18.

| Input | Version and download information |
| --- | --- |
| OneK1K | Dataset version: 1e44db10-b572-46cc-adae-dcc7acd44ca6<br>Collection: https://cellxgene.cziscience.com/collections/dde06e0f-ab3b-46be-96a2-a8082383c4a1<br>H5AD download: https://datasets.cellxgene.cziscience.com/1e44db10-b572-46cc-adae-dcc7acd44ca6.h5ad<br>Recorded input SHA-256: 14c5e9e70007a5e7dc047f7b29405773305e1a7b9791d0789af70649cf6f46ec |
| HLCA full | Dataset version: 5f863718-02a6-46cb-83e7-52be988b915b<br>Collection: https://cellxgene.cziscience.com/collections/6f6d381a-7701-4781-935c-db10d30de293<br>H5AD download: https://datasets.cellxgene.cziscience.com/5f863718-02a6-46cb-83e7-52be988b915b.h5ad<br>Recorded input SHA-256: ab7348fb57e9cf15077c60d9a62b990b92edf9a7028fead2675b3bb21c864308 |
| HLCA core | Dataset version: 688185ad-11c2-4172-a53a-f4f1f4076860<br>Collection: https://cellxgene.cziscience.com/collections/6f6d381a-7701-4781-935c-db10d30de293<br>H5AD download: https://datasets.cellxgene.cziscience.com/688185ad-11c2-4172-a53a-f4f1f4076860.h5ad<br>Recorded input SHA-256: 1cbdde1e513a31bdb6a3f70296e2d0612760d2af4032e239c94596ea87b44007 |
| TS 2.0 | Dataset version: 1c88f927-bcbb-4bb1-9881-281842945a2d<br>Collection: https://cellxgene.cziscience.com/collections/e5f58829-1a66-40b5-a624-9046778e74f5<br>H5AD download: https://datasets.cellxgene.cziscience.com/1c88f927-bcbb-4bb1-9881-281842945a2d.h5ad<br>Recorded input SHA-256: not available |

#### Supplementary Table 16. Experimental software identities

Exact experimental package identities are reported separately from version strings. The retained Harmony backend is part of harmonyEMA and is distinct from the independently installed official comparator. A CPU model is not recorded in the retained production-run metadata.

| Item | Recorded identity |
| --- | --- |
| Harmony comparator | Official Harmony v2.0.5; source SHA-256: 907a3c4808656f6bad5a8e314704f92a0cb159ae298390315d5c73794d9a0c6c |
| HarmonyEMA | harmonyEMA v0.3.0.9002; source SHA-256: 23bd97b2be20dfa687e2ebc7a3728cbe91e0d0aef0b155c26a9c370c7f590a67 |
| R / operating system | R 4.4.3 / Ubuntu 24.04.5 |
| BLAS / threads | OpenBLAS 0.3.34 / one computational thread |
| UMAP | umap-learn 0.6.0; seed 1 integration panel; UMAP random_state=0 |
| Source-identity audit | 50 regular files in the experimental HarmonyEMA source release matched the retained package tree. |
| Release validation | R CMD check: zero errors and zero warnings, with one note for unavailable optional packages. Matrix example executed; Seurat example syntax checked. |
| Code release plan | Source code and reproducibility materials are planned for public release after publication of this article at https://github.com/kkaadd007/Fengkai-Liu. |

#### Supplementary Table 17. Annotation categories used in Figure 6

All annotation categories and their display mappings on the shared 8,000-cell Tabula Sapiens 2.0 panel. Each field sums to 8,000 cells. Tissue and cell-type categories outside the six most frequent groups are grouped as Other only in the display; all donor categories remain distinct. The mapping is shared by the two methods.

| Field | Original category | Displayed category | Color | Panel cells |
| --- | --- | --- | --- | --- |
| tissue | Bladder | Bladder | #56B4E9 | 447 |
| tissue | Blood | Blood | #009E73 | 569 |
| tissue | Bone_Marrow | Other | #CDD2D6 | 209 |
| tissue | Ear | Other | #CDD2D6 | 35 |
| tissue | Eye | Other | #CDD2D6 | 261 |
| tissue | Fat | Fat | #D55E00 | 628 |
| tissue | Heart | Other | #CDD2D6 | 193 |
| tissue | Kidney | Other | #CDD2D6 | 83 |
| tissue | Large_Intestine | Other | #CDD2D6 | 232 |
| tissue | Liver | Other | #CDD2D6 | 170 |
| tissue | Lung | Lung | #E69F00 | 454 |
| tissue | Lymph_Node | Lymph_Node | #0072B2 | 840 |
| tissue | Mammary | Other | #CDD2D6 | 211 |
| tissue | Muscle | Other | #CDD2D6 | 340 |
| tissue | Ovary | Other | #CDD2D6 | 333 |
| tissue | Pancreas | Other | #CDD2D6 | 112 |
| tissue | Prostate | Other | #CDD2D6 | 148 |
| tissue | Salivary_Gland | Other | #CDD2D6 | 287 |
| tissue | Skin | Other | #CDD2D6 | 143 |
| tissue | Small_Intestine | Other | #CDD2D6 | 310 |
| tissue | Spleen | Spleen | #CC79A7 | 478 |
| tissue | Stomach | Other | #CDD2D6 | 229 |
| tissue | Testis | Other | #CDD2D6 | 61 |
| tissue | Thymus | Other | #CDD2D6 | 310 |
| tissue | Tongue | Other | #CDD2D6 | 271 |
| tissue | Trachea | Other | #CDD2D6 | 180 |
| tissue | Uterus | Other | #CDD2D6 | 167 |
| tissue | Vasculature | Other | #CDD2D6 | 299 |
| label | B cell | B cell | #0072B2 | 749 |
| label | BEST4+ enterocyte | Other | #CDD2D6 | 15 |
| label | CD4-positive, alpha-beta T cell | CD4-positive, alpha-beta T cell | #D55E00 | 641 |
| label | CD4-positive, alpha-beta thymocyte | Other | #CDD2D6 | 32 |
| label | CD8-positive, alpha-beta T cell | CD8-positive, alpha-beta T cell | #CC79A7 | 514 |
| label | CD8-positive, alpha-beta thymocyte | Other | #CDD2D6 | 7 |
| label | Langerhans cell | Other | #CDD2D6 | 2 |
| label | Leydig cell | Other | #CDD2D6 | 1 |
| label | Mueller cell | Other | #CDD2D6 | 5 |
| label | Schwann cell | Other | #CDD2D6 | 4 |
| label | T cell | Other | #CDD2D6 | 69 |
| label | T follicular helper cell | Other | #CDD2D6 | 1 |
| label | acinar cell | Other | #CDD2D6 | 10 |

Continued on next page

| Field | Original category | Displayed category | Color | Panel cells |
| --- | --- | --- | --- | --- |
| label | acinar cell of salivary gland | Other | #CDD2D6 | 77 |
| label | activated CD4-positive, alpha-beta T cell | Other | #CDD2D6 | 7 |
| label | activated CD8-positive, alpha-beta T cell | Other | #CDD2D6 | 9 |
| label | adipocyte | Other | #CDD2D6 | 1 |
| label | adventitial cell | Other | #CDD2D6 | 10 |
| label | alveolar adventitial fibroblast | Other | #CDD2D6 | 8 |
| label | basal cell | Other | #CDD2D6 | 214 |
| label | basal cell of prostate epithelium | Other | #CDD2D6 | 23 |
| label | basophil | Other | #CDD2D6 | 20 |
| label | bladder urothelial cell | Other | #CDD2D6 | 171 |
| label | blood vessel smooth muscle cell | Other | #CDD2D6 | 43 |
| label | bronchial smooth muscle cell | Other | #CDD2D6 | 3 |
| label | capillary endothelial cell | Other | #CDD2D6 | 102 |
| label | cardiac endothelial cell | Other | #CDD2D6 | 64 |
| label | ciliated epithelial cell | Other | #CDD2D6 | 3 |
| label | classical monocyte | Other | #CDD2D6 | 128 |
| label | club cell | Other | #CDD2D6 | 12 |
| label | colon endothelial cell | Other | #CDD2D6 | 4 |
| label | colon macrophage | Other | #CDD2D6 | 4 |
| label | common myeloid progenitor | Other | #CDD2D6 | 6 |
| label | conjunctival epithelial cell | Other | #CDD2D6 | 70 |
| label | connective tissue cell | Other | #CDD2D6 | 2 |
| label | corneal epithelial cell | Other | #CDD2D6 | 27 |
| label | duct epithelial cell | Other | #CDD2D6 | 25 |
| label | endothelial cell | Other | #CDD2D6 | 237 |
| label | endothelial cell of arteriole | Other | #CDD2D6 | 2 |
| label | endothelial cell of artery | Other | #CDD2D6 | 29 |
| label | endothelial cell of lymphatic vessel | Other | #CDD2D6 | 31 |
| label | endothelial cell of vascular tree | Other | #CDD2D6 | 8 |
| label | endothelial cell of venule | Other | #CDD2D6 | 2 |
| label | enterochromaffin-like cell | Other | #CDD2D6 | 2 |
| label | enterocyte of epithelium of large intestine | Other | #CDD2D6 | 30 |
| label | enterocyte of epithelium proper of duodenum | Other | #CDD2D6 | 85 |
| label | enterocyte of epithelium proper of ileum | Other | #CDD2D6 | 42 |
| label | enterocyte of epithelium proper of jejunum | Other | #CDD2D6 | 4 |
| label | enterocyte of epithelium proper of small intestine | Other | #CDD2D6 | 10 |
| label | enteroendocrine cell | Other | #CDD2D6 | 1 |
| label | enteroendocrine cell of small intestine | Other | #CDD2D6 | 3 |
| label | enteroglial cell | Other | #CDD2D6 | 9 |
| label | epithelial cell | Other | #CDD2D6 | 15 |
| label | epithelial cell of uterus | Other | #CDD2D6 | 10 |
| label | epithelial fate stem cell | Other | #CDD2D6 | 1 |
| label | erythrocyte | Other | #CDD2D6 | 111 |
| label | erythroid lineage cell | Other | #CDD2D6 | 1 |
| label | erythroid progenitor cell | Other | #CDD2D6 | 8 |
| label | eye photoreceptor cell | Other | #CDD2D6 | 11 |
| label | fast muscle cell | Other | #CDD2D6 | 6 |
| label | fibroblast | fibroblast | #009E73 | 543 |
| label | fibroblast of breast | Other | #CDD2D6 | 34 |

Continued on next page

| Field | Original category | Displayed category | Color | Panel cells |
| --- | --- | --- | --- | --- |
| label | fibroblast of cardiac tissue | Other | #CDD2D6 | 14 |
| label | gamma-delta T cell | Other | #CDD2D6 | 15 |
| label | glandular secretory epithelial cell | Other | #CDD2D6 | 3 |
| label | glial cell | Other | #CDD2D6 | 1 |
| label | granulocyte | Other | #CDD2D6 | 11 |
| label | hematopoietic cell | Other | #CDD2D6 | 2 |
| label | hematopoietic precursor cell | Other | #CDD2D6 | 26 |
| label | hematopoietic stem cell | Other | #CDD2D6 | 10 |
| label | hepatic stellate cell | Other | #CDD2D6 | 3 |
| label | hepatocyte | Other | #CDD2D6 | 48 |
| label | innate lymphoid cell | Other | #CDD2D6 | 15 |
| label | intermediate monocyte | Other | #CDD2D6 | 56 |
| label | interstitial cell of Cajal | Other | #CDD2D6 | 1 |
| label | intestinal crypt stem cell of colon | Other | #CDD2D6 | 12 |
| label | intestinal crypt stem cell of small intestine | Other | #CDD2D6 | 5 |
| label | intestinal tuft cell | Other | #CDD2D6 | 4 |
| label | intrahepatic cholangiocyte | Other | #CDD2D6 | 5 |
| label | ionocyte | Other | #CDD2D6 | 3 |
| label | keratocyte | Other | #CDD2D6 | 9 |
| label | kidney epithelial cell | Other | #CDD2D6 | 59 |
| label | large intestine goblet cell | Other | #CDD2D6 | 11 |
| label | leukocyte | Other | #CDD2D6 | 4 |
| label | luminal cell of prostate epithelium | Other | #CDD2D6 | 67 |
| label | luminal epithelial cell of mammary gland | Other | #CDD2D6 | 97 |
| label | lung multiciliated epithelial cell | Other | #CDD2D6 | 9 |
| label | macrophage | macrophage | #56B4E9 | 468 |
| label | male germ cell | Other | #CDD2D6 | 2 |
| label | mast cell | Other | #CDD2D6 | 70 |
| label | mature NK T cell | Other | #CDD2D6 | 64 |
| label | medullary thymic epithelial cell | Other | #CDD2D6 | 2 |
| label | melanocyte | Other | #CDD2D6 | 4 |
| label | mesenchymal cell | Other | #CDD2D6 | 1 |
| label | mesenchymal stem cell | Other | #CDD2D6 | 148 |
| label | mesenchymal stem cell of adipose tissue | Other | #CDD2D6 | 25 |
| label | mesothelial cell | Other | #CDD2D6 | 7 |
| label | microglial cell | Other | #CDD2D6 | 4 |
| label | monocyte | Other | #CDD2D6 | 195 |
| label | mononuclear phagocyte | Other | #CDD2D6 | 34 |
| label | mucus secreting cell | Other | #CDD2D6 | 3 |
| label | multiciliated columnar cell of tracheobronchial tree | Other | #CDD2D6 | 6 |
| label | mural cell | Other | #CDD2D6 | 5 |
| label | muscle cell | Other | #CDD2D6 | 6 |
| label | myeloid cell | Other | #CDD2D6 | 2 |
| label | myeloid dendritic cell | Other | #CDD2D6 | 23 |
| label | myeloid leukocyte | Other | #CDD2D6 | 9 |
| label | myo-medullary thymic epithelial cell | Other | #CDD2D6 | 2 |
| label | myoepithelial cell | Other | #CDD2D6 | 6 |
| label | myofibroblast cell | Other | #CDD2D6 | 35 |
| label | myometrial cell | Other | #CDD2D6 | 7 |

Continued on next page

| Field | Original category | Displayed category | Color | Panel cells |
| --- | --- | --- | --- | --- |
| label | naive thymus-derived CD4-positive, alpha-beta T cell | Other | #CDD2D6 | 71 |
| label | naive thymus-derived CD8-positive, alpha-beta T cell | Other | #CDD2D6 | 9 |
| label | natural killer cell | Other | #CDD2D6 | 124 |
| label | neuro-medullary thymic epithelial cell | Other | #CDD2D6 | 2 |
| label | neuron | Other | #CDD2D6 | 2 |
| label | neutrophil | neutrophil | #E69F00 | 469 |
| label | non-classical monocyte | Other | #CDD2D6 | 25 |
| label | oocyte | Other | #CDD2D6 | 1 |
| label | ovarian surface epithelial cell | Other | #CDD2D6 | 3 |
| label | pancreatic A cell | Other | #CDD2D6 | 1 |
| label | pancreatic D cell | Other | #CDD2D6 | 1 |
| label | pancreatic PP cell | Other | #CDD2D6 | 1 |
| label | pancreatic acinar cell | Other | #CDD2D6 | 35 |
| label | pancreatic ductal cell | Other | #CDD2D6 | 18 |
| label | pancreatic stellate cell | Other | #CDD2D6 | 4 |
| label | paneth cell of colon | Other | #CDD2D6 | 3 |
| label | paneth cell of epithelium of small intestine | Other | #CDD2D6 | 13 |
| label | pericyte | Other | #CDD2D6 | 81 |
| label | peritubular myoid cell | Other | #CDD2D6 | 1 |
| label | plasma cell | Other | #CDD2D6 | 205 |
| label | plasmacytoid dendritic cell | Other | #CDD2D6 | 10 |
| label | platelet | Other | #CDD2D6 | 9 |
| label | progenitor cell of mammary luminal epithelium | Other | #CDD2D6 | 12 |
| label | pulmonary alveolar type 1 cell | Other | #CDD2D6 | 21 |
| label | pulmonary alveolar type 2 cell | Other | #CDD2D6 | 73 |
| label | pulmonary ionocyte | Other | #CDD2D6 | 2 |
| label | radial glial cell | Other | #CDD2D6 | 1 |
| label | regular atrial cardiac myocyte | Other | #CDD2D6 | 38 |
| label | regulatory T cell | Other | #CDD2D6 | 33 |
| label | respiratory tract goblet cell | Other | #CDD2D6 | 8 |
| label | retina horizontal cell | Other | #CDD2D6 | 1 |
| label | retinal bipolar neuron | Other | #CDD2D6 | 2 |
| label | retinal blood vessel endothelial cell | Other | #CDD2D6 | 14 |
| label | retinal ganglion cell | Other | #CDD2D6 | 1 |
| label | retinal pigment epithelial cell | Other | #CDD2D6 | 2 |
| label | salivary gland cell | Other | #CDD2D6 | 8 |
| label | sebocyte | Other | #CDD2D6 | 2 |
| label | serous cell of epithelium of bronchus | Other | #CDD2D6 | 1 |
| label | serous cell of epithelium of trachea | Other | #CDD2D6 | 4 |
| label | skeletal muscle satellite stem cell | Other | #CDD2D6 | 41 |
| label | slow muscle cell | Other | #CDD2D6 | 3 |
| label | small intestine goblet cell | Other | #CDD2D6 | 14 |
| label | smooth muscle cell | Other | #CDD2D6 | 131 |
| label | spermatid | Other | #CDD2D6 | 26 |
| label | spermatocyte | Other | #CDD2D6 | 20 |
| label | spermatogonium | Other | #CDD2D6 | 1 |
| label | stratified squamous epithelial cell | Other | #CDD2D6 | 78 |
| label | stromal cell | Other | #CDD2D6 | 29 |
| label | stromal cell of ovary | Other | #CDD2D6 | 218 |

Continued on next page

| Field | Original category | Displayed category | Color | Panel cells |
| --- | --- | --- | --- | --- |
| label | supporting cell of vestibular epithelium | Other | #CDD2D6 | 3 |
| label | taste receptor cell | Other | #CDD2D6 | 2 |
| label | tendon cell | Other | #CDD2D6 | 4 |
| label | theca cell | Other | #CDD2D6 | 8 |
| label | thymic fibroblast type 1 | Other | #CDD2D6 | 22 |
| label | thymic fibroblast type 2 | Other | #CDD2D6 | 28 |
| label | thymocyte | Other | #CDD2D6 | 4 |
| label | tissue-resident macrophage | Other | #CDD2D6 | 11 |
| label | tongue muscle cell | Other | #CDD2D6 | 3 |
| label | tracheal goblet cell | Other | #CDD2D6 | 3 |
| label | transit amplifying cell of colon | Other | #CDD2D6 | 3 |
| label | transit amplifying cell of small intestine | Other | #CDD2D6 | 1 |
| label | tuft cell of colon | Other | #CDD2D6 | 3 |
| label | type B pancreatic cell | Other | #CDD2D6 | 2 |
| label | type L enteroendocrine cell | Other | #CDD2D6 | 2 |
| label | vascular associated smooth muscle cell | Other | #CDD2D6 | 39 |
| label | vein endothelial cell | Other | #CDD2D6 | 35 |
| label | ventricular cardiac muscle cell | Other | #CDD2D6 | 18 |
| label | vestibular dark cell | Other | #CDD2D6 | 1 |
| donor | TSP1 | TSP1 | #4477AA | 338 |
| donor | TSP10 | TSP10 | #C46C37 | 193 |
| donor | TSP11 | TSP11 | #568E8A | 19 |
| donor | TSP12 | TSP12 | #956B8B | 82 |
| donor | TSP13 | TSP13 | #A9C1D9 | 8 |
| donor | TSP14 | TSP14 | #F2B5BC | 1441 |
| donor | TSP15 | TSP15 | #91C09A | 48 |
| donor | TSP17 | TSP17 | #DCD39A | 25 |
| donor | TSP19 | TSP19 | #A5DDEC | 43 |
| donor | TSP2 | TSP2 | #EE6677 | 1055 |
| donor | TSP20 | TSP20 | #D29AC1 | 65 |
| donor | TSP21 | TSP21 | #B9CD8C | 1073 |
| donor | TSP25 | TSP25 | #CAB58F | 1282 |
| donor | TSP26 | TSP26 | #A79BCB | 104 |
| donor | TSP27 | TSP27 | #E0B08F | 930 |
| donor | TSP28 | TSP28 | #A6CCC7 | 153 |
| donor | TSP3 | TSP3 | #228833 | 36 |
| donor | TSP30 | TSP30 | #BDB0BA | 138 |
| donor | TSP4 | TSP4 | #CCBB44 | 204 |
| donor | TSP5 | TSP5 | #66CCEE | 27 |
| donor | TSP6 | TSP6 | #AA3377 | 118 |
| donor | TSP7 | TSP7 | #7B9F35 | 418 |
| donor | TSP8 | TSP8 | #906C36 | 142 |
| donor | TSP9 | TSP9 | #5C4D8C | 58 |

#### Supplementary Table 18. Additional legacy GSE194122 full-cell graph measurements

All 30 retained full-cell graph rows from the separate legacy GSE194122 implementation, labeled in the archive as harmony fork 2.1.0.9002. The harmony backend in this table is a research backend, not the official Harmony v2.0.5 comparator used in the current analysis. Preprocessing, iteration budgets and evaluation scope differ. These rows are not pooled with, and do not add to, the 102 current-version fits. $n$.a. retains values not recorded or not applicable.

| Cells | Method | Seed | Time (s) | Full ARI | Full NMI | Full macro purity | Full cell purity | Full connectivity |
|---|---|---|---|---|---|---|---|---|
| 16000 | harmony | 2 | 4.534 | 0.54579562 | 0.75063858 | 0.45765000 | 0.71317917 | 0.87949856 |
| 16000 | harmony | 3 | 4.179 | 0.55639351 | 0.75803761 | 0.45831513 | 0.71219167 | 0.88996988 |
| 16000 | harmony | 1 | 4.416 | 0.54911281 | 0.75467150 | 0.45828895 | 0.71145000 | 0.89233519 |
| 16000 | unintegrated | 0 | n.a. | 0.40735156 | 0.73070208 | 0.49080402 | 0.73668333 | 0.90810481 |
| 16000 | emeans_init | 2 | 4.366 | 0.59804063 | 0.76361525 | 0.45834638 | 0.71188750 | 0.89293215 |
| 16000 | emeans_init | 3 | 3.904 | 0.51294973 | 0.75371579 | 0.45871872 | 0.71262917 | 0.88699305 |
| 16000 | emeans_init | 1 | 3.941 | 0.57560145 | 0.75847514 | 0.45668973 | 0.71083333 | 0.89076041 |
| 16000 | ema_default | 2 | 4.347 | 0.56538866 | 0.75959397 | 0.45863767 | 0.71349167 | 0.89075658 |
| 16000 | ema_default | 3 | 4.047 | 0.56707839 | 0.75922139 | 0.45995873 | 0.71419583 | 0.88415928 |
| 16000 | ema_default | 1 | 4.031 | 0.57179248 | 0.75844594 | 0.45950700 | 0.71270000 | 0.89104315 |
| 90261 | harmony | 2 | 36.845 | 0.59056290 | 0.77174172 | 0.48769528 | 0.73263388 | 0.89799331 |
| 90261 | harmony | 3 | 36.209 | 0.52901016 | 0.75461293 | 0.48840207 | 0.73285841 | 0.89504826 |
| 90261 | harmony | 1 | 35.577 | 0.49402158 | 0.74615358 | 0.48758332 | 0.73098459 | 0.90076351 |
| 90261 | unintegrated | 0 | n.a. | 0.44266593 | 0.74653355 | 0.53395538 | 0.75990295 | 0.92473367 |
| 90261 | emeans_init | 2 | 26.549 | 0.51930995 | 0.75180332 | 0.48834043 | 0.73239162 | 0.89801085 |
| 90261 | emeans_init | 3 | 26.987 | 0.47070054 | 0.74778380 | 0.48670286 | 0.73177784 | 0.89596038 |
| 90261 | emeans_init | 1 | 28.805 | 0.56525022 | 0.75910163 | 0.48727626 | 0.73147059 | 0.89710099 |
| 90261 | ema_default | 2 | 27.157 | 0.54990395 | 0.76277461 | 0.48896410 | 0.73389467 | 0.89615143 |
| 90261 | ema_default | 3 | 25.389 | 0.49303972 | 0.75325758 | 0.48938111 | 0.73425880 | 0.89626863 |
| 90261 | ema_default | 1 | 26.038 | 0.52523263 | 0.75216691 | 0.48944982 | 0.73409040 | 0.89639010 |
| 64000 | harmony | 2 | 16.759 | 0.58320821 | 0.76396577 | 0.48425898 | 0.73104687 | 0.90216214 |
| 64000 | harmony | 3 | 16.601 | 0.59632227 | 0.76842494 | 0.48341959 | 0.73099271 | 0.90074916 |
| 64000 | harmony | 1 | 17.160 | 0.55587140 | 0.75855859 | 0.48219195 | 0.72947917 | 0.90484451 |
| 64000 | unintegrated | 0 | n.a. | 0.44462215 | 0.74055230 | 0.52662327 | 0.75669688 | 0.91915574 |
| 64000 | emeans_init | 2 | 15.522 | 0.55980014 | 0.75781982 | 0.48235567 | 0.72942917 | 0.90464784 |
| 64000 | emeans_init | 3 | 15.132 | 0.51116023 | 0.75762177 | 0.48270605 | 0.72911563 | 0.90653728 |
| 64000 | emeans_init | 1 | 16.070 | 0.58032907 | 0.76468369 | 0.48148974 | 0.72999583 | 0.90467477 |
| 64000 | ema_default | 2 | 15.878 | 0.49777082 | 0.75516174 | 0.48361195 | 0.73116667 | 0.90249714 |
| 64000 | ema_default | 3 | 16.103 | 0.57067513 | 0.76124576 | 0.48359706 | 0.73108542 | 0.89982871 |
| 64000 | ema_default | 1 | 16.079 | 0.50196161 | 0.75185605 | 0.48324874 | 0.73141771 | 0.90481120 |

### Supplementary Figure 1. Full parameter screen

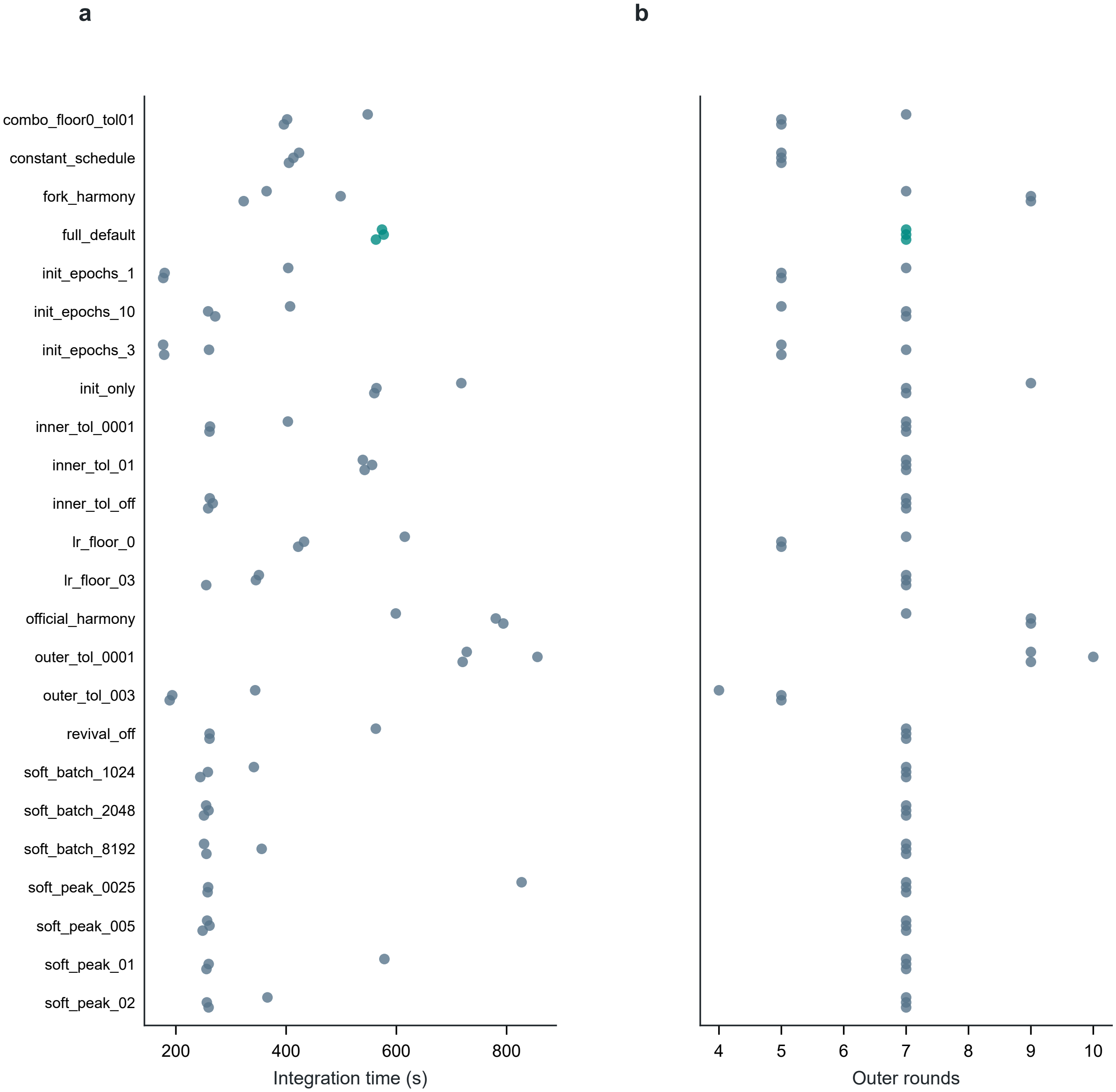



Time and actual outer rounds for all 24 settings. Each point is one seed; no setting is omitted. Requested controls yielding identical saved outputs are listed in Supplementary Table 11.

### Supplementary Figure 2. Tabula Sapiens 2.0 work accounting

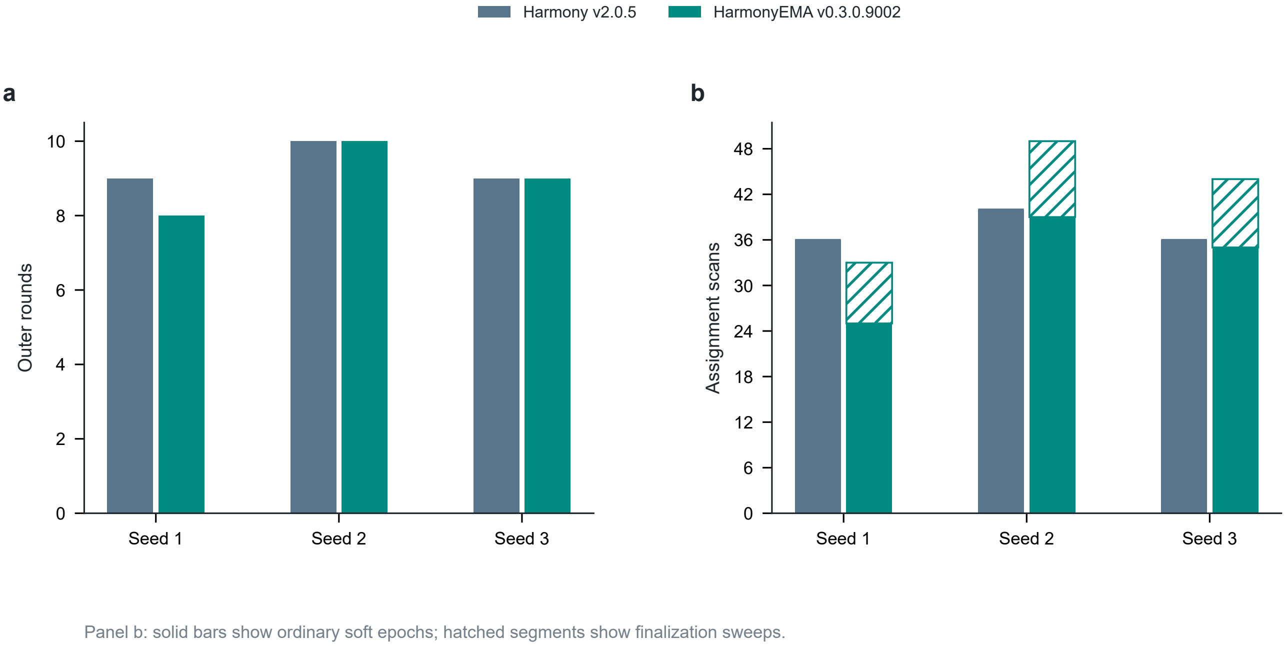


a, Outer rounds for each analyzed seed. b, Ordinary soft epochs and finalization sweeps. Harmony v2.0.5 uses no separate finalization sweep; HarmonyEMA v0.3.0.9002 uses one per outer round. Assignment scans are a work descriptor, not a complete count of arithmetic operations.
